# Pervasive collective regulation of metabolic rate across animal species

**DOI:** 10.64898/2026.12.21.775883

**Authors:** Abigail G. Grassick, Lianne Allen-Jacobson, Alexis D. Earl, Jay W. Love, Craig W. Osenberg, Andrew M. Hein

## Abstract

The sublinear scaling of metabolic rate with body size is among the most widespread regularities in biology. Whether similar physiological scaling relationships emerge at higher levels of organization and what may cause them remains unclear. By analyzing thousands of published metabolic experiments, we show that metabolic rates of animal groups scale sublinearly with group size, such that individuals decrease energy expenditure as groups grow. This relationship is remarkably similar to the scaling of metabolic rate with body size in unitary organisms, and occurs in species varying widely in social organization and physical integration. In some species, conspecific cues alone can induce metabolic slowing. Our results reveal that in many animals, metabolism is regulated collectively and as a result, physiological scaling extends beyond individual organisms.

---

The tendency of animals to form groups is widespread and found in species from colonial rotifers to social primates. By interacting with others, group members can often enhance their own fitness [1, 2], through mechanisms including extended sensory perception [3, 4], more efficient resource acquisition [5], and improved defense [6–8]. However, grouping can also impose costs through processes like heightened competition [9, 10] and increased exposure to infectious disease [11]. While grouping can exert both positive and negative effects on demographic rates and the fitness of group members [12–15], it is widely assumed that these effects are mediated by ecological processes rather than physiological ones. Individual organisms are assumed to be physiologically independent, with each individual’s physiology determined by its own traits. This assumption underpins numerous scientific approaches, from the design of physiological experiments [16] to the construction of models of metabolic demand, productivity, and demography in ecological populations and communities [17–21].

A counterpoint to this assumption dates back to the early 20th century, when Pierre Grassé [22] and Warder Allee [23] hypothesized instead that individuals within groups collectively regulate one another’s physiology, a phenomenon Allee termed “mass physiology” [23]. Since then, studies of animal species including humans [24, 25] have found effects of grouping on physiological properties such as growth rate [26], lifespan [27], stress hormone levels [28, 29], heart rate [24], and metabolism [30–35] that are not readily attributable to effects of grouping on ecological factors such as competition for food or respiratory gasses. Moreover, “stocking density” effects on growth and digestive function are commonly reported in agriculture and aquaculture [36, 37]. Yet, how widespread such physiological effects of grouping may be across animal species, and whether they are governed by universal quantitative relationships remains unknown.

Here, we study the effect of grouping on metabolic rate, the rate at which organisms flux energy and materials [38]. Metabolic rate sets the pace of ontogenetic growth [39], development [40], reproduction [41], and many other physiological processes [42–44], and could therefore serve as a master variable through which processes at the group level could affect the physiology of group members. Moreover, because individual metabolic processes contribute to the emergence of population- and ecosystem-level dynamics [21, 45, 46], changes in metabolism arising from grouping have the potential to help explain seemingly paradoxical patterns of metabolic and productivity scaling at higher levels of organization [39, 46, 47].

Several studies have quantified how whole-group metabolic rate varies with group size in eusocial insects [48–51] and in group-living marine invertebrates with shared circulatory systems [52, 53], and have shown that individuals in larger groups have lower metabolic rates. Moreover, in these species, whole-colony metabolic rate, *Y* (watts), scales with the mass of the entire colony, *M* (kg), following the same functional relationship that describes the scaling of whole organism metabolic rate with body size in unitary organisms [48, 52–54]: *Y* = *αM* ^*b*^, where *α* is a scaling coefficient, and *b* is a scaling exponent. This finding of apparently convergent metabolic scaling in colonies of obligate group-living organisms and in unitary organisms has led to the hypothesis that highly integrated animal groups and unitary organisms may share common resource supply constraints [49, 52], or that selection on energy capture and use has resulted in convergent size scaling in colonies and individual organisms [49].

While these explanations may hold for obligate group-living organisms, animal species vary widely in the degree to which social grouping is a central part of life history; eusocial insects and physically-integrated colonial invertebrates are at one end of this spectrum, and species that form loose, ephemeral social groups are at the other [55, 56]. Although changes in group size have been shown to induce changes in metabolic rate in animals that are neither eusocial nor physically integrated (e.g., [31, 32, 35]), it is unclear whether consistent, quantitative relationships between group size and individual metabolic rate occur in such species.

## Metabolic scaling in animal groups

In animals, an individual’s metabolic rate, *y* (watts), is strongly correlated with its body size [57, 58]. This relationship is typically well-described by a power law, *y* = *am*^*b*^, where *a* is a scaling coefficient that depends on body temperature [59], *m* is body mass (kg), and *b* is a scaling exponent that is typically less than one. If individuals are physiologically independent of one another, the total metabolic rate, *Y*, of a group [48], or population [60] of *N* organisms of the same body size is then simply 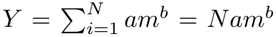. This formulation is widely used to scale up the metabolic demand to groups, populations, and ecological communities [17, 20, 60, 61]. If, on the other hand, individuals in a group exhibit fractional changes in metabolic rate that depend on the group’s size [48–52], this effect can be captured through a group size-dependence of the metabolic scaling coefficient, *a*. If the relationship between metabolic rates of individual group members and group size follows a power law [49, 50] such that *a*(*N*) = *a*_0_*N* ^*β*^, where *β* determines the shape of the group-size dependence of individual metabolic rates, whole-group metabolic rate, *Y*, is then,

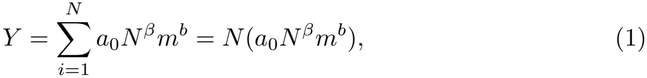

When *β <* 0, individuals flux less energy per unit time when they are members of a large group than when they belong to a small one. When *β* = *b* − 1, Equation (1) reduces to the functional form assumed in past studies with *Y* ∝ *M* ^*b*^ [48–51].

To determine how whole-group metabolic rate changes with group size, and to test whether metabolic rates of individuals within groups may change as group size changes, we compiled published studies containing metabolic rate, group size, and body mass measurements of metazoan species along with published intraspecific metabolic scaling exponent estimates for unitary animals (Materials and Methods). Our dataset, which included measurements from thousands of individual metabolic rate experiments conducted over more than 80 years, spanned a wide range of metazoan clades, including chordates, arthropods, cnidarians, ctenophores, and bryozoans (Fig. 1A). By combining these data with a phylogenetic tree of metazoans, we tested for general patterns of metabolic scaling with group size (Materials and Methods).

**Fig. 1.**
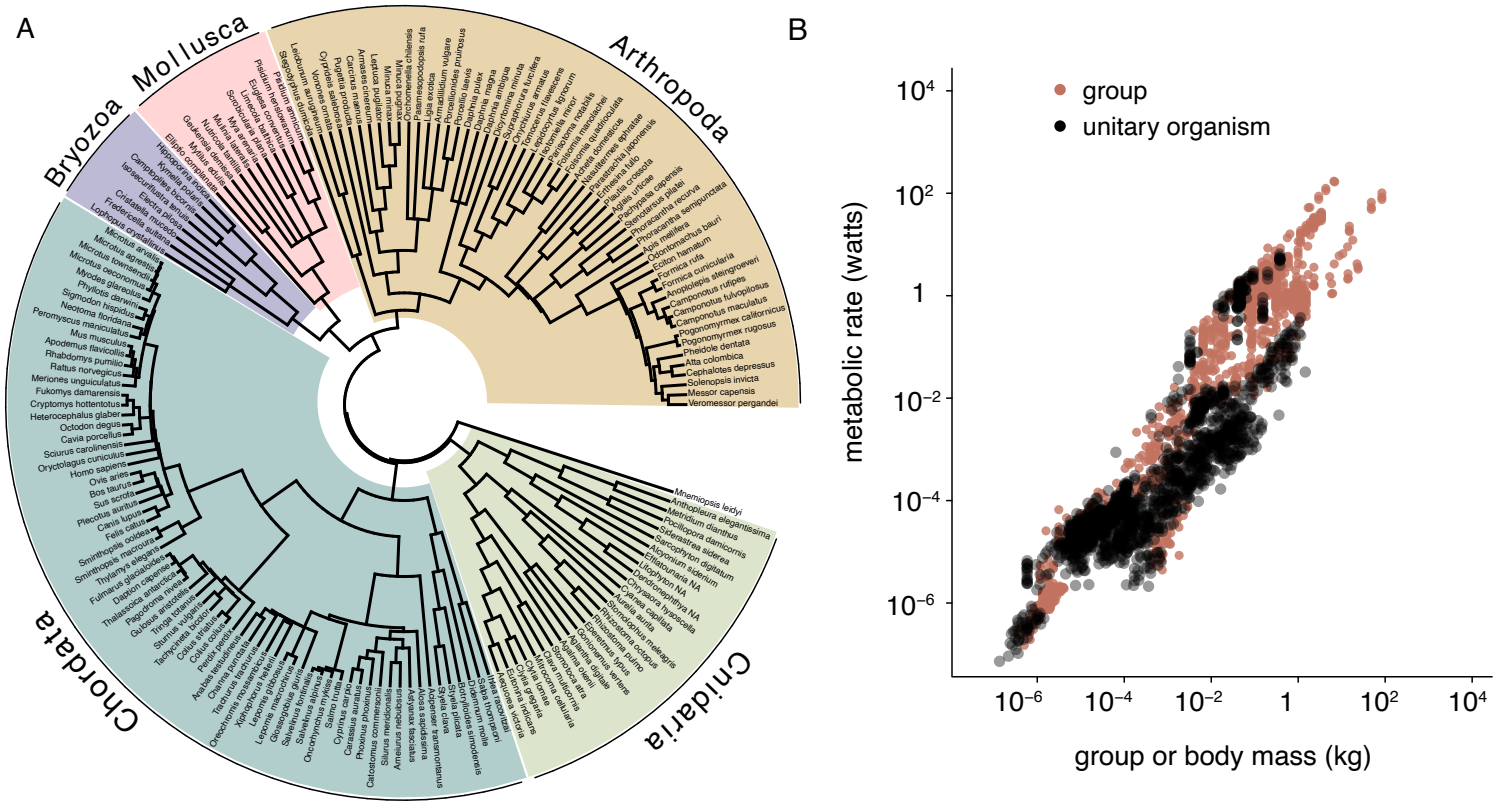
Metabolic scaling in unitary animals and animal groups. **(A)** Phylogenetic tree of metazoan species included in our analysis. *Mnemiopsis leidyi* (uncolored) was the sole representative from phylum, Ctenophora. **(B)** Individual metabolic rate measurements for unitary animals (black) or animal groups (red). Points represent metabolic rate measurements from individual experiments, not species means.

## Allometric scaling of individual and group metabolic rates

Across species, metabolic rates varied by over nine orders of magnitude (Fig. 1B). Over this range, raw metabolic rate measurements from unitary organisms (Fig. 1B, black points) showed a similar relationship with body mass to the relationship between whole-group metabolic rate and group mass (Fig. 1B, orange points). Within species, metabolic rate of unitary organisms increased with body mass following power law relationships as reported in past studies (e.g., [62, 63]) with scaling exponents, *b*, that were below 1 in most species (Fig. 2A; *b <* 1 in 85% of unitary species; confidence intervals exclude 1 in 59% of species). When averaged over all unitary species, the metabolic scaling exponent, *b* = 0.81 (95%CI: [0.73, 0.89]) was significantly less than 1, but did not differ significantly from 0.75 (Table S1).

**Fig. 2.**
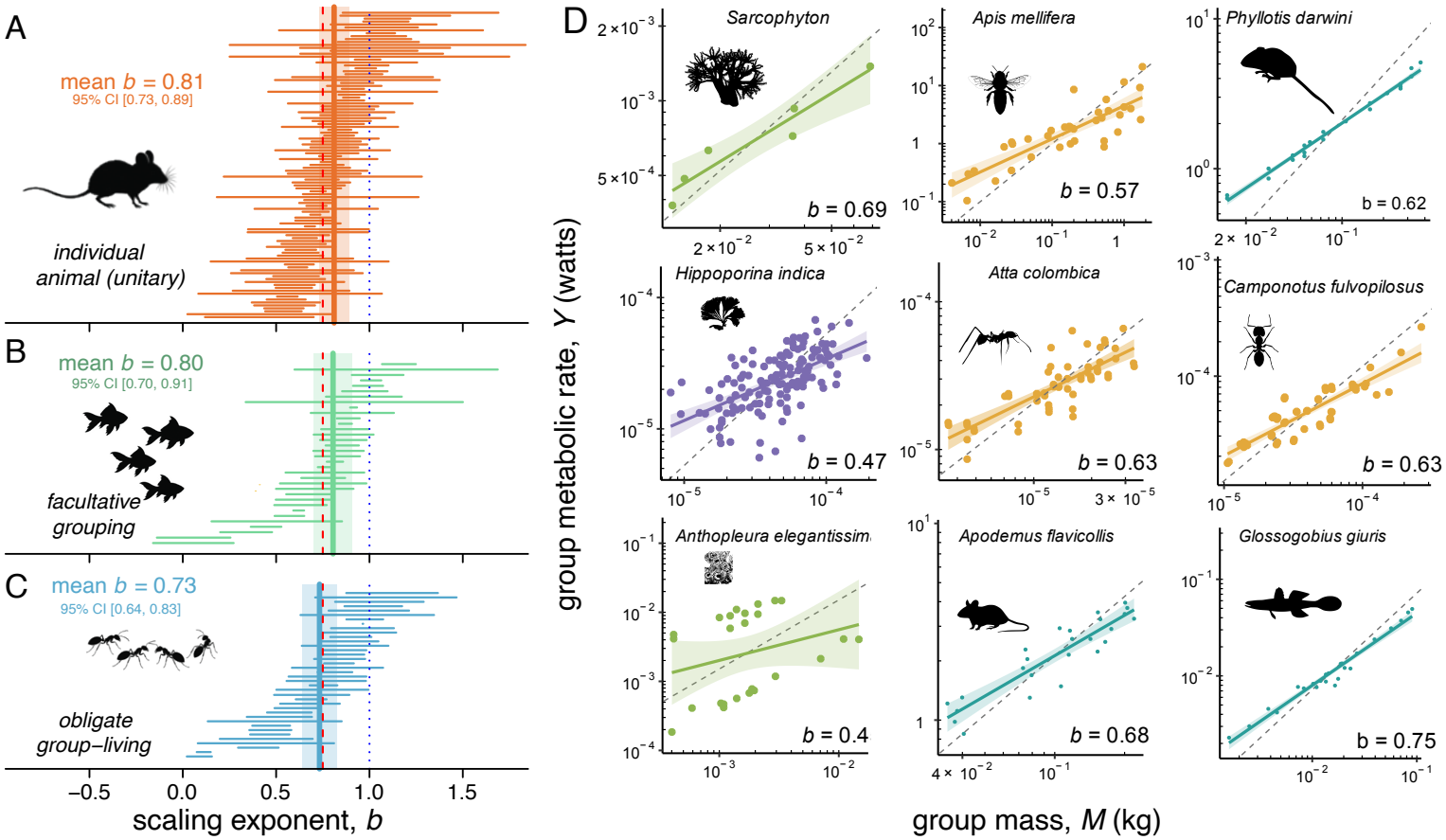
Intraspecific metabolic scaling exponents. **(A)** Metabolic scaling exponents describing scaling of individual metabolic rate with individual body mass in unitary metazoans. **(B)** Metabolic scaling exponent describing scaling of group metabolic rate with group mass in facultatively grouping species, and **(C)** and in obligately group-living species. In A-C, horizontal intervals indicate 95% confidence intervals of estimated metabolic scaling exponent for each species. Vertical lines indicate mean exponent value (solid), *b* = 0.75 (dashed) and *b* = 1 (dotted). **(D)** Intraspecific scaling of whole-group metabolic rate (watts) with group mass (kg) in a sample of animal species from four different phyla: cnidaria (green), bryozoa (purple), arthropoda (orange), and chordata (teal).

The relationship between whole-group metabolic rate and group mass followed a similar relationship to that relating metabolic rate and body mass in unitary organisms (b= 0.76; 95%CI: [0.68, 0.85]; Fig. 2B-D), and both facultatively grouping and obligate group-living species had a similar range of exponents (Fig. 2A-C). Whole-group metabolic rate scaled with group mass to a power that was, on average, significantly less than 1, but indistinguishable from 0.75 (facultative: *b* = 0.80 [0.70-0.91]; obligate *b* = 0.73 [0.63, 0.83]), and 89% of *b* estimates for individual species were less than 1 (67% of confidence intervals excluded 1). Furthermore, there was no significant difference between average scaling exponents of unitary organisms, groups of facultatively grouping species, or groups of obligately group-living species (p=0.16, Table S2). These qualitative conclusions did not change if eusocial insects were excluded from the analysis (group: *b* = 0.76 [0.67, 0.84], group vs. unitary *p* = 0.12), and conclusions were robust to cross-validation by species (Fig. S1).

If body sizes are independent of group size (Materials and Methods), the sublinear scaling of whole-group metabolic rate with group mass implies that, as groups become larger, each individual in the group uses energy at a lower rate, and this was indeed evident in the data (Fig. 3A-F). When extended across species, accounting for among-species differences in body mass, individual metabolic rates decrease in proportion to group size, *N*, raised to the power *β* = −0.27 (95%CI = [−0.30, −0.24; Fig. 3G). This scaling is remarkably similar to the −1/4 power scaling relationship that describes how a unit of tissue within an individual organism scales with that organism’s body mass [38, 60], mirroring previous findings in social insect colonies [49]. Scaling exponents between species with morphologically-determined division of labor and species with no such polyphenism did not differ (*p* = 0.85), nor was there a difference between scaling exponents of endotherms and ectotherms (*p* = 0.82, Table S1).

**Fig. 3.**
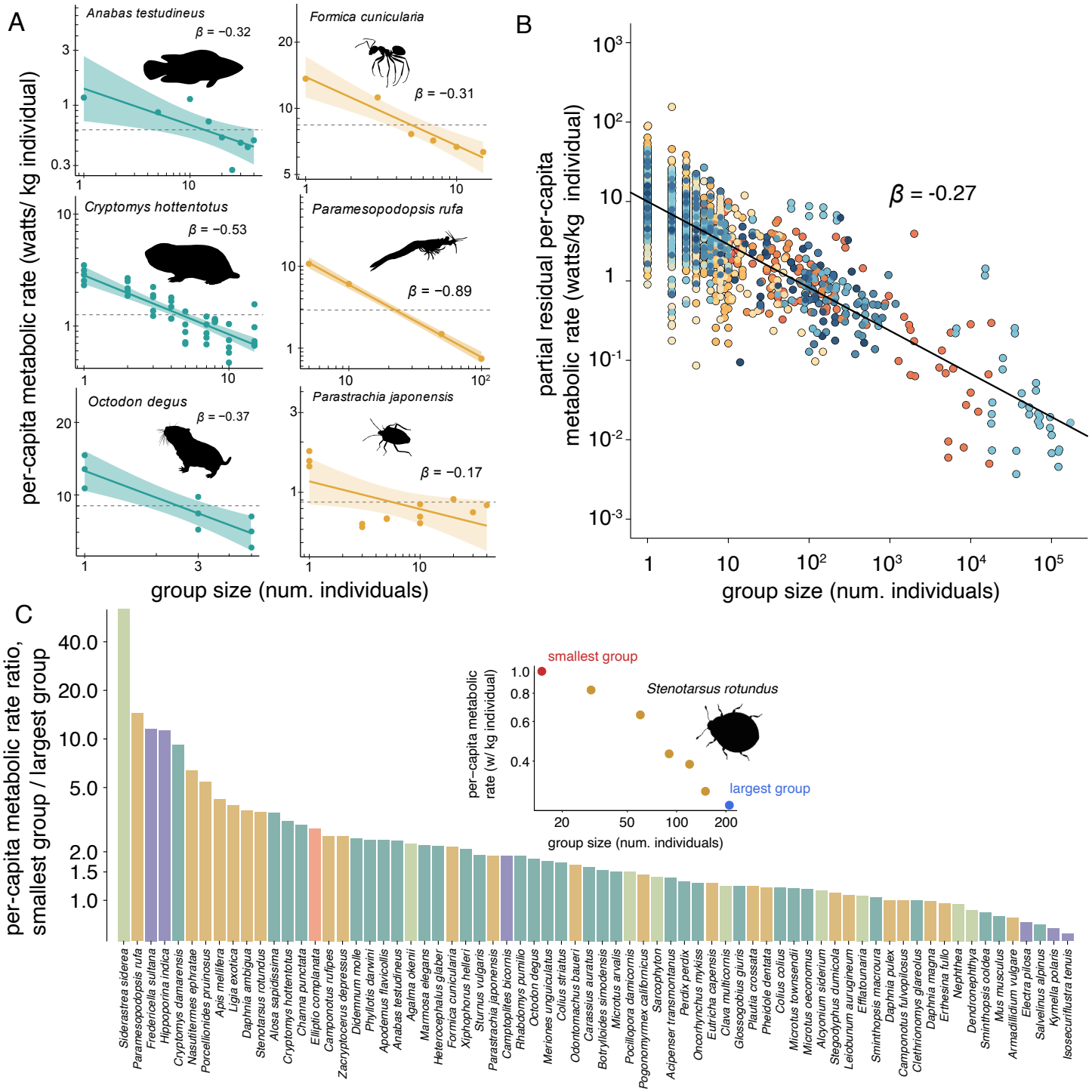
Individual metabolic rates decrease as group size increases. **(A)** Per-capita metabolic rate as a function of group size for six example species. Per-capita mass-specific energy flux (watts kg−1 individual−1) decreases with increasing group size. **(B)** Partial residuals of the model log_10_(*Y/M*) = log_10_(*α*_0_) + *β* log_10_(group size) + *ω* log_10_(body mass) + *S*, where *S* is a random effect of species (Materials and Methods) showing the effect of group size on per-capita metabolic rate (*β* = −0.27, 95% CI = [−0.30, −0.24]). Colors indicate different species. **(C)** Ratio of per-capita metabolic rate in the smallest group studied over per-capita metabolic rate in the largest group studied. 54% of studies have a ratio above 1.5. Inset shows how ratio is computed from data for an example species, *Stenotarsus rotundus*; points in inset are mean metabolic rate at each group size; metabolic ratio is the ratio of per-capita metabolic rate in the smallest group to the per-capita metabolic rate in the largest group. Values above 1 indicate metabolic slowing in the larger group.

## Group size-induced changes in individual metabolic rates

In most published studies, individual animals were partitioned into group size treatments and each animal was only studied in a group of a single size. However, several experiments reported the metabolic rates measured from the same animals under multiple grouping conditions. Such studies measured metabolic rates of groups, then experimentally altered group sizes, either reducing group size by removing individuals [35, 50], splitting formerly fused groups [53], or increasing group size by fusing smaller groups into larger ones [53] (Fig. 4A-D). Although these studies were held-out in our analyses of group size scaling of per-capita metabolic rates (Materials and Methods), we found that changes in per-capita metabolic rates following experimental reduction or augmentation of group sizes were predictable based on the scaling of per-capita metabolic rate inferred from our earlier analysis (Fig. 3); metabolic rates of individuals in experimentally reduced or fused groups exhibited per-capita metabolic rates that were, on average, proportional to the new group size or mass to the power *β* = −0.27 (Fig. 4A-D, dashed line; 4E). Importantly, in the group-size alteration experiments shown in Figure 4, metabolic rates of the same individuals were measured prior to, and following group size manipulations. Thus, observed changes in metabolic rate were induced by experimental manipulation of group size, demonstrating predictable plasticity in metabolism.

**Fig. 4.**
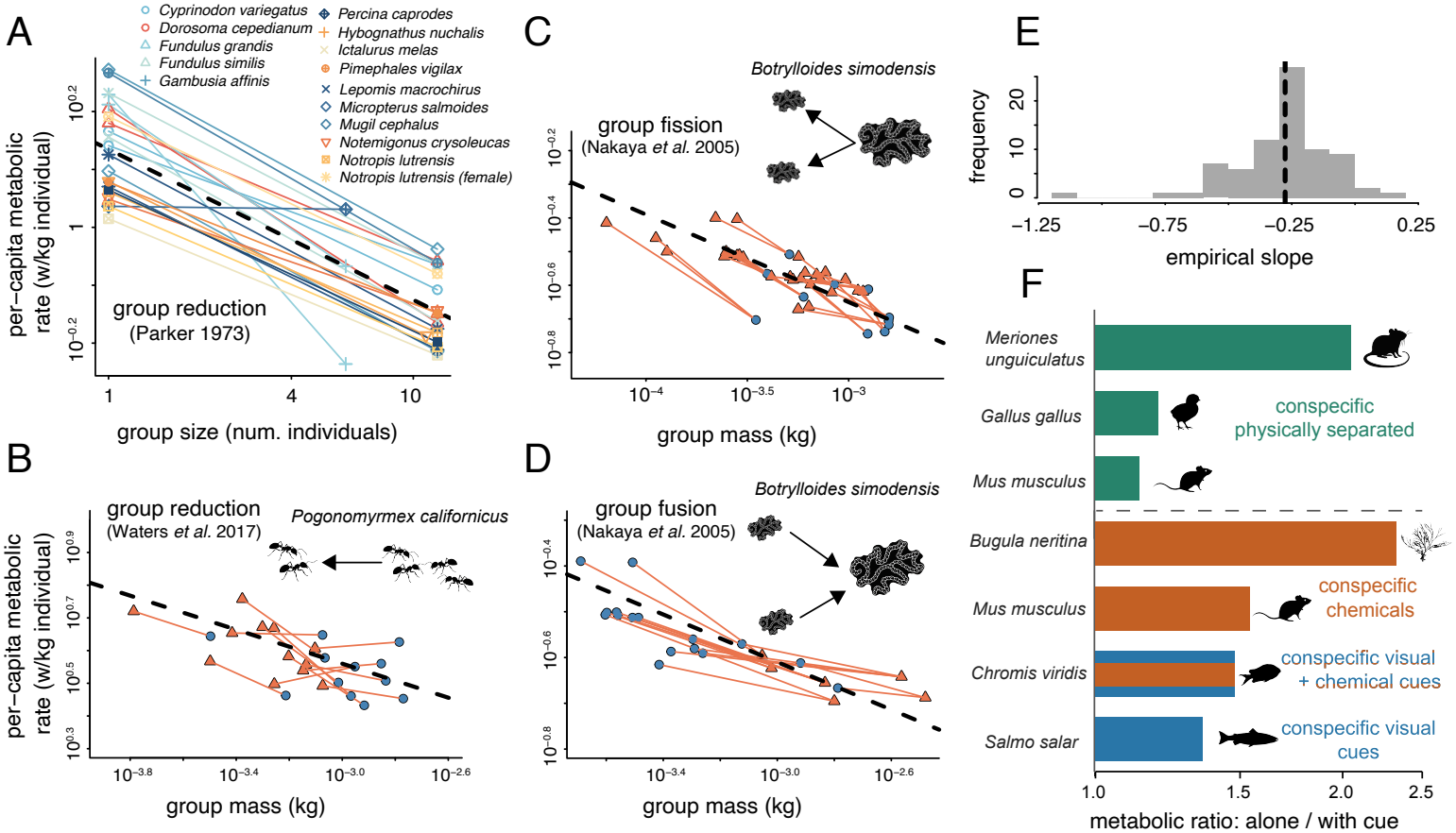
Experimentally induced changes in metabolic rates. **(A)** Effect of reducing group size on metabolic rates in 14 species of fishes [35]. Dashed line in panels A-D indicates −0.27-power scaling of per-capita metabolic rate with group size/mass (Fig. 3B). **(B)** Effect of reducing colony size on metabolic rates of the ant, *Pogonomyrmex californicus* [50]. Blue circles show initial size; orange triangles show reduced size. Lines connect original to reduced colonies. **(C)** Effect of reducing group size or **(D)** increasing group size via fusion in colonies of the ascidian, *Botrylloides simodensis* [53]. Blue circles show initial size; orange triangles show colonies after they were split or fused. **(E)** Histogram of log-log slope connecting groups in panels A-C prior to, and following manipulation. Vertical line indicates −0.27. **(F)** Ratio of metabolic rate in isolation over metabolic rate in the presence of a physically separated conspecific (green), conspecific chemical cues (orange), or visual cues (blue); data from [31, 72, 72, 79–82].

## Resource supply constraints and scaling of group metabolism

To explore the proximate mechanisms that governed responses of individual metabolic rate to changes in group size, we sought to test two hypotheses for collective regulation of metabolism in groups. First, group size could affect the metabolic rates of individuals through a supply-limitation mechanism [49, 52, 53, 64] analogous to the mechanisms thought to produce allometric metabolic scaling in unitary organisms [58, 60] and resource use scaling in human cities [65, 66]; that is, structural constraints on resource supply networks that scale allometrically with group size could induce allometric scaling of group metabolism [49, 52]. In the animal species studied here, individuals differ in the degree to which they share physically-integrated circulatory systems. If the common cause of allometric metabolic scaling of group metabolic rate with group size is driven by the scaling of shared resource supply networks [49, 52], species in which individuals were physically fused and shared circulatory systems such as corals and other colonial marine invertebrates [52] might be expected to exhibit different scaling exponents from species in which individuals were in close physical proximity but lacked common circulatory systems, and species in which individuals were neither physically fused nor in constant close physical proximity with another. However, scaling exponents did not differ significantly among species in different classes of physical integration (*p* = 0.69, Table S2). Thus, species need not have physically fused resource supply networks to exhibit sublinear scaling of whole-group metabolic rate with group size.

An alternative supply-driven mechanism could involve local oxygen depletion or active regulation of oxygen supply that scales allometrically with group size. Oxygen depletion can occur in animal aggregations at extremely high densities [67], whereas active regulation of respiratory gasses has been documented in eusocial insect colonies across colony sizes (e.g. [68, 69]). Species from studies that provided explicit evidence that oxygen was not globally depleted (see Materials and Methods; 52/72 grouping species) and those that did not (20/72 species) had statistically indistinguishable exponents (*p* = 0.65). Moreover, our finding that species with integrated supply networks and those that maintained close physical proximity did not exhibit different scaling exponents from those in which individuals moved freely further suggests that local oxygen depletion effects were not responsible for observed metabolic scaling. Although no study directly measured local oxygen supply within groups, studies in which individuals were separated by a permeable barrier designed to reduce physical proximity among group mates still found strong reductions in metabolisms of animals in such groups relative to solitary controls (Fig. 4F, *conspecific physically separated* studies). Regarding active regulation of respiratory gas supply, we found no difference between the scaling exponents of eusocial insects, some of which are known to actively regulate oxygen and CO_2_ through behavioral mechanisms [69] and all other grouping species (*p* = 0.93), nor did studies report evidence of active respiratory gas regulation in species other than eusocial insects. Thus, while effects of grouping on respiratory gas supply can impact metabolic rate under some circumstances [67, 68], such effects alone are insufficient to explain the scaling of whole-group metabolic rates with group size across the range of species included in our analysis.

## Induced self-regulation of metabolic rate in groups

An alternative mechanism by which individuals in larger groups may exhibit lower metabolic rates is if individuals modify their behavior [50] or physiology in the presence of conspecifics in a way that lowers their metabolic rates [70–72]. In bacteria, reduced metabolism of individuals in larger groups is induced by chemical communication among individuals, and engineered strains lacking receptors for these communication molecules do not reduce their metabolic rates in the presence of conspecifics [73]. We asked whether a similar mechanism of active metabolic regulation may be responsible for the patterns we observed. To test this, we compiled studies that measured changes in metabolic rate of a focal animal when the animal was exposed to chemical cues alone, visual cues alone, or mixed chemical and visual cues. Down-regulation of metabolic rate under such conditions has been shown to occur in bryozoans, fish, birds, and mammals (Fig. 4F). Moreover, such cues can reduce metabolic rate by 1.3-2.3 fold relative to controls in which no conspecifics are present and no cues are provided – effect sizes that are well within the range of grouping-induced reductions in metabolic rate in our broader dataset (Fig. 3C). Conspecific cue-induced reductions in metabolic rate are also consistent with other physiological responses to social interactions, for instance, that interacting with a social partner reduces human heart rate, even if group members interact over a video screen [25], or that exposure to conspecific chemical cues modulates oxytocin-dependent neural activity in the brain of zebrafish in a way that alters appetite and feeding behavior [74].

## Conclusions

Our findings reveal widespread sublinear scaling of metabolic rate with group size in species distributed broadly across the tree of metazoan life. The exponent of the power law relating whole-group metabolic rate to group mass varies among species with an average value very close to 3/4. This average exponent is not significantly different from the average exponent of the intraspecific power law relating individual metabolic rate to body mass in unitary animals. Sublinear scaling of whole-group metabolism emerges because, in most species, individuals reduce their metabolic rates as group size, *N*, increases. Past work on the dependence of metabolism on population size has emphasized the complex interplay between active regulation of metabolism and resource availability [70, 71, 75]. Despite this, we find that changes in individual metabolic rates in response to experimentally-induced changes in group size are often predictable using the scaling relationships reported here (Fig. 4A-E).

Prevailing theories of metabolic regulation within unitary organisms posit that sublinear scaling of metabolic rate with body size is due to shared physiological constraints on resource supply networks [38, 58, 60] or to life-history optimization through natural selection on ontogenetic growth and reproduction [63]. Our analyses suggest that neither of these mechanisms, on its own, is likely to fully account for the scaling of group metabolism. We find remarkably similar scaling exponents for whole-group metabolic rate in species with vastly different modes of physical interaction among individuals, from those where individuals share fused resource supply networks, to those where individuals move and interact freely within loosely organized groups. If, on the other hand, natural selection for optimized growth and reproduction determined the scaling of whole-group metabolic rate as has been argued to be the case for unitary organisms [63], our finding that obligate group-living species, including eusocial insects, where selection has been proposed to act at the level of groups [49, 76], and facultatively grouping species, where selection acts primarily on individuals, have indistinguishable scaling exponents requires a more complex selection scenario than simple optimization of individual life history. Our results thus challenge the idea that the same mechanisms invoked to explain allometric scaling of metabolism in unitary organisms might translate cleanly to explain metabolic scaling in animal groups [49, 52, 53].

Our results could have far-reaching implications for physiology, ecology, and evolution. Experiments designed to measure individual metabolic rates or to test effects of grouping on other physiological properties such as the energetic cost of locomotion (e.g., [35, 77]) that do not account for collective regulation of metabolism risk misinterpreting measurements. Similarly, studies of population and community metabolic rates and productivity that assume individuals are metabolically independent [17, 18, 20, 60, 61] could systematically over-estimate population and community metabolic rates if populations are partitioned into groups of metabolically coupled individuals. Our findings may also provide justification for a key assumption in recent work on the stability of ecological communities: that intra-specific and inter-specific rates of population growth have different density dependencies [19]. If animals lower metabolic rates and, consequently, demographic rates [41, 63, 78] when conspecific density (but not heterospecific density) increases, the density dependence caused by interspecific and intraspecific interactions is likely to differ.

Our work reveals that collective regulation of metabolic rate is widespread across animal species, and that species as distinct as corals, social insects, mammals, fish, and birds exhibit similar relationships between the metabolic rates of individuals and the size of the group to which they belong. Joining a larger group induces metabolic slowing, whereas reductions in an individual’s group size cause metabolic hastening. This finding requires a radical shift from the historic view of individuals as physiologically distinct entities. Rather, metabolic rate, and likely, the multitude of physiological processes that follow from it, including rates of ontogenetic growth [38], development [40], aging and reproduction [41], is regulated not solely by an individual’s own traits, but also by the group to which it belongs.

## Acknowledgments

We thank J.F. Gillooly, B.T. Martin, and members of the Hein and Osenberg laboratories for useful comments and discussion. This research was supported by NSF IOS-2338596 and EF-2222478 to AMH, NSF DBI-2410520 to ADE, Maturo Funds to LA-J, and by the Keck Foundation (to CWO and collaborators). This work is dedicated to the memory of our colleague and friend Chen Hou. **Author contributions:** AGG, LA-J, CWO, and AMH conceptualized the study and developed the methodology. AGG, LA-J, ADE and JWL performed data gathering and meta analysis, AGG, JWL, and AMH analyzed data. LA-J, CWO, and AMH secured funding and oversaw the project. AGG, LA-J, and AMH wrote the manuscript with input from all authors.

## References

[1] Ulrich, Y., Saragosti, J., Tokita, C.K., Tarnita, C.E., Kronauer, D.J.: Fitness benefits and emergent division of labour at the onset of group living. Nature 560(7720), 635–638 (2018)

[2] Hein, A.M., Rosenthal, S.B., Hagstrom, G.I., Berdahl, A., Torney, C.J., Couzin, I.D.: The evolution of distributed sensing and collective computation in animal populations. eLife 4, 10955 (2015) 10.7554/eLife.10955

[3] Berdahl, A., Torney, C.J., Ioannou, C.C., Faria, J.J., Couzin, I.D.: Emergent sensing of complex environments by mobile animal groups. Science 339(6119), 574–576 (2013)

[4] Cavagna, A., Cimarelli, A., Giardina, I., Parisi, G., Santagati, R., Stefanini, F., Viale, M.: Scale-free correlations in starling flocks. Proceedings of the National Academy of Sciences 107(26), 11865–11870 (2010)

[5] Yip, E.C., Powers, K.S., Avilés, L.: Cooperative capture of large prey solves scaling challenge faced by spider societies. Proceedings of the National Academy of Sciences 105(33), 11818–11822 (2008)

[6] Sampaio, E., Couzin, I.D.: Deception in motion. Science 394(6827), 935–937 (2026) 10.1126/science.aek0041

[7] Pilgrim, C., Bate, A.M., Sigalou, A., Aellen, M., Morford, J., Warren, E., Krupenye, C., Biro, D., Mann, R.P.: Many-eyes and sentinels in selfish and cooperative groups. Proceedings of the National Academy of Sciences 123(33), 2536017123 (2026)

[8] Pacher, K., Bierbach, D., Sevinchan, Y., Vollmoeller, C., Juarez-Lopez, A., Jiménez-Jiménez, J.E., Krause, S., Wolf, M., Romanczuk, P., Arias-Rodríguez, L., Krause, J.: Better and faster decisions by larger fish shoals in the wild. Science Advances 11(31), 8600 (2025) 10.1126/sciadv.adt8600

[9] Makuya, L., Schradin, C.: Why we should study solitary species to understand the costs of group-living. Ethology (2026)

[10] Majer, M., Holm, C., Lubin, Y., Bilde, T.: Cooperative foraging expands dietary niche but does not offset intra-group competition for resources in social spiders. Scientific reports 8(1), 11828 (2018)

[11] Townsend, A.K., Hawley, D.M., Stephenson, J.F., Williams, K.E.: Emerging infectious disease and the challenges of social distancing in human and non-human animals. Proceedings of the Royal Society B: Biological Sciences 287(1932), 20201039 (2020)

[12] Courchamp, F., Clutton-Brock, T., Grenfell, B.: Inverse density dependence and the allee effect. Trends in ecology & evolution 14(10), 405–410 (1999)

[13] De Paoli, H., Van Der Heide, T., Van Den Berg, A., Silliman, B.R., Herman, P.M., Van De Koppel, J.: Behavioral self-organization underlies the resilience of a coastal ecosystem. Proceedings of the national academy of sciences 114(30), 8035–8040 (2017)

[14] Gil, M.A., Baskett, M.L., Munch, S.B., Hein, A.M.: Fast behavioral feedbacks make ecosystems sensitive to pace and not just magnitude of anthropogenic environmental change. Proceedings of the National Academy of Sciences 117(41), 25580–25589 (2020)

[15] Bonin, M.C., Boström-Einarsson, L., Munday, P.L., Jones, G.P.: The prevalence and importance of competition among coral reef fishes. Annual Review of Ecology, Evolution, and Systematics 46(1), 169–190 (2015)

[16] Killen, S.S., Cortese, D., Cotgrove, L., Chretien, E., Christensen, E., Crespel, A., Jolles, J., Pineda, M., Tiddy, I.C., Fu, C., et al.: Further integrating social context into comparative and environmental physiology. Journal of Experimental Biology 229(3), 251374 (2026)

[17] Allen, A.P., Gillooly, J., Brown, J.: Linking the global carbon cycle to individual metabolism. Functional Ecology 19(2), 202–213 (2005)

[18] Stark, K.A., Clegg, T., Bernhardt, J.R., Grainger, T.N., Kempes, C.P., Savage, V., O’Connor, M.I., Pawar, S.: Toward a more dynamic metabolic theory of ecology to predict climate change effects on biological systems. The American Naturalist 205(3), 285–305 (2025)

[19] Hatton, I.A., Mazzarisi, O., Altieri, A., Smerlak, M.: Diversity begets stability: Sublinear growth and competitive coexistence across ecosystems. Science 383(6688), 8488 (2024)

[20] Schramski, J.R., Dell, A.I., Grady, J.M., Sibly, R.M., Brown, J.H.: Metabolic theory predicts whole-ecosystem properties. Proceedings of the National Academy of Sciences 112(8), 2617–2622 (2015)

[21] Wickman, J., Litchman, E., Klausmeier, C.A.: Eco-evolutionary emergence of macroecological scaling in plankton communities. Science 383(6684), 777–782 (2024) 10.1126/science.adk6901

[22] Grassé, P.-P.: Sociétés animales et effet de groupe. Experientia 2(3), 77–82 (1946)

[23] Allee, W.C.: Recent studies in mass physiology. Biological Reviews 9(1), 1–48 (1934)

[24] Kamarck, T.W., Peterman, A.H., Raynor, D.A.: The effects of the social environment on stress-related cardiovascular activation: Current findings, prospects, and implications. Annals of Behavioral Medicine 20(4), 247–256 (1998)

[25] Kambara, A., Mitsuishi, H., Harada, Y.: Does the presence of a friend reduce cardiovascular response to stress even over a screen? Plos one 19(12), 0314562 (2024)

[26] Matte, J.-M.O., Fraser, D.J., Grant, J.W.: Meta-analysis reveals that density-dependent growth, survival, and their trade-off vary systematically among habitats and taxa. Canadian Journal of Zoology 103, 1–15 (2025)

[27] Salguero-Gómez, R.: More social species live longer, have longer generation times and longer reproductive windows. Philosophical Transactions of the Royal Society B: Biological Sciences 379(1916), 20220459 (2024) 10.1098/rstb.20220459

[28] Markham, A.C., Gesquiere, L.R., Alberts, S.C., Altmann, J.: Optimal group size in a highly social mammal. Proceedings of the National Academy of Sciences 112(48), 14882–14887 (2015) 10.1073/pnas.1517794112

[29] Bessa, E., Sadoul, B., McKenzie, D.J., Geffroy, B.: Group size, temperature and body size modulate the effects of social hierarchy on basal cortisol levels in fishes. Hormones and Behavior 136, 105077 (2021) 10.1016/j.yhbeh.2021.105077

[30] Schleuter, D., Haertel-Borer, S., Fischer, P., Eckmann, R.: Respiration rates of eurasian perch perca fluviatilis and ruffe: Lower energy costs in groups. Transactions of the American Fisheries Society 136(1), 43–55 (2007) 10.1577/T06-123.1

[31] Nadler, L.E., Killen, S.S., McClure, E.C., Munday, P.L., McCormick, M.I.: Shoaling reduces metabolic rate in a gregarious coral reef fish species. Journal of Experimental Biology 219(18), 2802–2805 (2016) 10.1242/jeb.139493

[32] Burford, B.P., Carey, N.t., Gilly, W.F., Goldbogen, J.A.: Grouping reduces the metabolic demand of a social squid. Marine Ecology Progress Series 612, 141–150 (2019) 10.3354/meps12880

[33] Lutermann, H., Bennett, N.C., Speakman, J.R., Scantlebury, M.: Energetic benefits of sociality offset the costs of parasitism in a cooperative mammal. PLOS ONE 8(2), 57969 (2013) 10.1371/journal.pone.0057969

[34] Clark, R.M., Fox, T.P., Fewell, J.H.: Cooperation by harvester ant queens brings direct energetic benefits during colony founding. Behavioral Ecology and Sociobiology 79(1), 7 (2025) 10.1007/s00265-024-03551-7

[35] Parker, J. Faust R.: Reduced metabolic rates in fishes as a result of induced schooling. Transactions of the American Fisheries Society 102(1), 125–131 (1973) 10.1577/1548-8659(1973)102⟨125:RMRIFA⟩2.0.CO;2

[36] Song, W., Jiang, Q., He, Y., Ma, B., Tang, Y., Zhao, J.: Crowding-induced physiological stress, not aggression, makes high stocking density more worthy of attention in aquaculture. Aquaculture, 743700 (2026)

[37] Goo, D., Kim, J., Choi, H., Park, G., Han, G., Kil, D.Y.: Effect of stocking density and sex on growth performance, meat quality, and intestinal barrier function in broiler chickens. Poultry science 98(3), 1153–1160 (2019)

[38] Brown, J.H., Gillooly, J.F., Allen, A.P., Savage, V.M., West, G.B.: Toward a metabolic theory of ecology. Ecology 85(7), 1771–1789 (2004)

[39] Hatton, I.A., Dobson, A.P., Storch, D., Galbraith, E.D., Loreau, M.: Linking scaling laws across eukaryotes. Proceedings of the National Academy of Sciences 116(43), 21616–21622 (2019)

[40] Gillooly, J.F., Charnov, E.L., West, G.B., Savage, V.M., Brown, J.H.: Effects of size and temperature on developmental time. Nature 417(6884), 70–73 (2002)

[41] Brown, J.H., Hall, C.A., Sibly, R.M.: Equal fitness paradigm explained by a trade-off between generation time and energy production rate. Nature Ecology & Evolution 2(2), 262–268 (2018)

[42] Storey, K.B., Storey, J.M.: Metabolic rate depression in animals: transcriptional and translational controls. Biological Reviews 79(1), 207–233 (2004) 10.1017/S1464793103006195

[43] Biffo, S., Ruggero, D., Santoro, M.M.: The crosstalk between metabolism and translation. Cell Metabolism 36(9), 1945–1962 (2024) 10.1016/j.cmet.2024.07.022

[44] Gillooly, J.F., Allen, A.P., Brown, J.H., Elser, J.J., Del Rio, C.M., Savage, V.M., West, G.B., Woodruff, W.H., Woods, H.A.: The metabolic basis of whole-organism rna and phosphorus content. Proceedings of the National Academy of Sciences 102(33), 11923–11927 (2005)

[45] Hatton, I.A., McCann, K.S., Fryxell, J.M., Davies, T.J., Smerlak, M., Sinclair, A.R.E., Loreau, M.: The predator-prey power law: Biomass scaling across terrestrial and aquatic biomes. Science 349(6252), 6284 (2015) 10.1126/science.aac6284

[46] Fant, L., Ghedini, G.: Biomass competition connects individual and community scaling patterns. Nature Communications 15(1), 9916 (2024) 10.1038/s41467-024-54307-w

[47] Nidzieko, N.J.: Allometric scaling of estuarine ecosystem metabolism. Proceedings of the National Academy of Sciences 115(26), 6733–6738 (2018)

[48] Waters, J.S., Holbrook, C.T., Fewell, J.H., Harrison, J.F.: Allometric scaling of metabolism, growth, and activity in whole colonies of the seed-harvester ant pogonomyrmex californicus. The American Naturalist 176(4), 501–510 (2010)

[49] Hou, C., Kaspari, M., Vander Zanden, H.B., Gillooly, J.F.: Energetic basis of colonial living in social insects. Proceedings of the National Academy of Sciences 107(8), 3634–3638 (2010)

[50] Waters, J.S., Ochs, A., Fewell, J.H., Harrison, J.F.: Differentiating causality and correlation in allometric scaling: ant colony size drives metabolic hypometry. Proceedings of the Royal Society B: Biological Sciences 284(1849), 20162582 (2017)

[51] Pequeno, P.A., Glazier, D.S.: Divergent evolution of colony-level metabolic scaling in ants. Journal of Animal Ecology 94(6), 1285–1293 (2025)

[52] Nakaya, F., Saito, Y., Motokawa, T.: Switching of metabolic-rate scaling between allometry and isometry in colonial ascidians. Proceedings of the Royal Society B: Biological Sciences 270(1520), 1105 (2003)

[53] Nakaya, F., Saito, Y., Motokawa, T.: Experimental allometry: effect of size manipulation on metabolic rate of colonial ascidians. Proceedings of the Royal Society B: Biological Sciences 272(1575), 1963 (2005)

[54] Allen-Jacobson, L.M.: Life in a Colony: Growth, Morphology, and Metabolic Scaling. University of Florida, ??? (2018)

[55] Rothberg, S.E., Henry, E.G., Gil, M.A.: Pervasive loose sociality can drive demographic allee effects. Trends in Ecology & Evolution (2026)

[56] Love, J., Nayak, A., Grassick, A.G., Kong, L.-W., Henry, E.G., Gil, M.A., Fahimipour, A.K., Pennell, M., Hein, A.M.: Evolutionary dynamics of collective behavior across the tree of ray-finned fishes. Proceedings of the National Academy of Sciences 123(45), 2611720123 (2026) 10.1073/pnas.2611720123

[57] Kleiber, M.: Body size and metabolism. Hilgardia 6(11), 315–353 (1932)

[58] West, G.B., Brown, J.H., Enquist, B.J.: A general model for the origin of allometric scaling laws in biology. Science 276(5309), 122–126 (1997)

[59] Gillooly, J.F., Brown, J.H., West, G.B., Savage, V.M., Charnov, E.L.: Effects of size and temperature on metabolic rate. science 293(5538), 2248–2251 (2001)

[60] Enquist, B.J., Kempes, C.P.: From cells to the biosphere: The expanding role of metabolic scaling theory in biology. Annual Review of Ecology, Evolution, and Systematics 57 (2026)

[61] Damuth, J.: Population density and body size in mammals. Nature 290(5808), 699–700 (1981) 10.1038/290699a0

[62] Glazier, D.S.: Beyond the ‘3/4-power law’: variation in the intra- and interspecific scaling of metabolic rate in animals. Biological Reviews 80(4), 611–662 (2005) 10.1017/S1464793105006834

[63] White, C.R., Alton, L.A., Bywater, C.L., Lombardi, E.J., Marshall, D.J.: Metabolic scaling is the product of life-history optimization. Science 377(6608), 834–839 (2022)

[64] Shik, J.Z., Hou, C., Kay, A., Kaspari, M., Gillooly, J.F.: Towards a general life-history model of the superorganism: predicting the survival, growth and reproduction of ant societies. Biology Letters 8(6), 1059 (2012)

[65] Bettencourt, L.M., Lobo, J., Helbing, D., Kühnert, C., West, G.B.: Growth, innovation, scaling, and the pace of life in cities. Proceedings of the national academy of sciences 104(17), 7301–7306 (2007)

[66] Bettencourt, L.M.: The origins of scaling in cities. science 340(6139), 1438–1441 (2013)

[67] Brierley, A.S., Cox, M.J.: Shapes of krill swarms and fish schools emerge as aggregation members avoid predators and access oxygen. Current Biology 20(19), 1758–1762 (2010)

[68] Weidenmüller, A., Kleineidam, C., Tautz, J.: Collective control of nest climate parameters in bumblebee colonies. Animal Behaviour 63(6), 1065–1071 (2002)

[69] Majoe, M., N. Cook, C.: Wing-fanning as a model for behavioural plasticity and collective regulation in social insects. Insectes Sociaux, 1–18 (2026)

[70] DeLong, J.P., Hanley, T.C., Vasseur, D.A.: Competition and the density dependence of metabolic rates. Journal of Animal Ecology 83(1), 51–58 (2014)

[71] Estevens, R., Heinrichs, A.L., Ghedini, G.: Drivers of metabolic density-dependence: how resource availability and conspecific cues affect phytoplankton metabolism. Oikos 2026, 12116 (2026) 10.1002/oik.12116

[72] Lovass, M.K., Marshall, D.J., Ghedini, G.: Conspecific chemical cues drive density-dependent metabolic suppression independently of resource intake. Journal of Experimental Biology 223(17), 224824 (2020)

[73] An, J.H., Goo, E., Kim, H., Seo, Y.-S., Hwang, I.: Bacterial quorum sensing and metabolic slowing in a cooperative population. Proceedings of the National Academy of Sciences 111(41), 14912–14917 (2014)

[74] Wee, C.L., Song, E., Nikitchenko, M., Herrera, K.J., Wong, S., Engert, F., Kunes, S.: Social isolation modulates appetite and avoidance behavior via a common oxytocinergic circuit in larval zebrafish. Nature Communications 13(1), 2573 (2022) 10.1038/s41467-022-29765-9

[75] Yashchenko, V., Fossen, E.I., Kielland, Ø.N., Einum, S.: Negative relationships between population density and metabolic rates are not general. Journal of Animal Ecology 85(4), 1070–1077 (2016) 10.1111/1365-2656.12515

[76] Wilson, E.O., Hölldobler, B.: Eusociality: origin and consequences. Proceedings of the National Academy of Sciences 102(38), 13367–13371 (2005)

[77] Zhang, Y., Lauder, G.V.: Energy conservation by collective movement in schooling fish. Elife 12, 90352 (2024)

[78] Savage, V.M., Gillooly, J.F., Brown, J.H., West, G.B., Charnov, E.L.: Effects of body size and temperature on population growth. The American Naturalist 163(3), 429–441 (2004)

[79] Millidine, K.J., Metcalfe, N.B., Armstrong, J.D.: Presence of a conspecific causes divergent changes in resting metabolism, depending on its relative size. Proceedings of the Royal Society B: Biological Sciences 276(1675), 3989–3993 (2009) 10.1098/rspb.2009.1219

[80] Mortola, J.P.: Social interaction and the thermogenic response of chicken hatchlings. Physiology & Behavior 232, 113317 (2021) 10.1016/j.physbeh.2021.113317. Accessed 2026-11-14

[81] Martin, R.A., Fiorentini, M., Connors, F.: Social facilitation of reduced oxygen consumption in Mus musculus and Meriones unguiculatus. Comparative Biochemistry and Physiology Part A: Physiology 65(4), 519–522 (1980) 10.1016/0300-9629(80)90072-9. Accessed 2026-12-04

[82] Herreid, C.F., Schlenker, E.H.: Energetics of mice in stable and unstable social conditions: Evidence of an air-borne factor affecting metabolism. Animal Behaviour 28(1), 20–28 (1980) 10.1016/S0003-3472(80)80004-2. Accessed 2026-12-04

