## Supplementary material for "Pervasive collective regulation of metabolic rate across animal species": methods and supplemental information

### Materials and Methods

#### Compiling published studies of metabolic scaling

To identify previously published studies that contained metabolic rate and group size and body size data that could be used in our analyses, we performed searches using Google Scholar and a standardized set of search terms. We performed searches using all permutations containing one word from each of three categories: scaling-related terms (size dependence, allometry, astogeny, size-dependent, isometry, group effects, social thermoregulation, density dependent, scaling), grouping related terms (population, colony, group, body size, number, huddle, aggregate), and metabolism related terms (respiration, metabolism, metabolic rate, respiration rate, oxygen consumption). We also searched all relevant literature cited by and citing studies we found through our initial search.

#### Group metabolic rate and group size data

Because we sought to characterize the shape of the relationship between whole-group metabolic rate and group size (number of individuals and/or group mass), we excluded studies from further analysis if they included metabolic rate measurements from fewer than three different group sizes (with the exception of the analysis shown in Fig. 4A, which used data that were not included in our primary analyses shown in Figs 1-3).

When possible, we extracted raw metabolic rate and size measurements from tables. For published studies that contained raw data in figures only, raw measurements were digitally extracted from figures using DATATHIEF (2006) or WEBPLOT DIGITIZER (v4). In cases where raw metabolic rate and mass measurements were reported by a given study, we estimated the scaling exponent, $b$, of whole-organism or whole-group metabolic rate as a function of body mass (unitary organisms) or group mass (groups), and the variance of $b$ using ordinary least squares regression of the logarithm of whole-group metabolic rate expressed in watts as a function of the logarithm of the whole-group mass expressed in kilograms. When both raw data and scaling exponent estimates were reported, we used raw data to compute our own estimate of the scaling exponent. Studies or experimental treatments deliberately conducted under hypoxic conditions or with documented uncontrolled hypoxia were not included (see also *Quantifying food availability and oxygen limitation* below).

#### Intraspecific scaling of metabolic rate with body size for unitary organisms

As a point of reference, we wished to compare the scaling of whole-group metabolic rate with group size to the intraspecific scaling of the metabolic rate of unitary organisms with body mass. We thus also compiled data from previously published studies that reported metabolic rate data for individual animals across a range of individual body mass values for a given species. Additionally, some previous studies reported exponent estimates from fits of $\log_{10}(y) = \log_{10}(a) + b \log_{10}(m)$ to metabolic rate and body mass data (or a temperature-corrected variant of this relationship, e.g. [1]). We used exponent estimates from such studies provided (1) it was stated in the study that metabolic rate measurements were made on individual animals (i.e., not inferred from bulk metabolic rate measurements taken from groups of animals), (2) provided sample size and an estimate of uncertainty associated with the exponent estimate (e.g., 95% confidence interval, standard error). We also required that scaling exponents were estimated using OLS or a method that allowed us to convert the estimate to an OLS estimate.

The majority of scaling exponent estimates that were not accompanied by raw data used to produce the estimate were from a single study [1]. We excluded estimates from this study for which raw data from another study were available (we instead estimated the scaling exponent using data from the original study). We also excluded estimates if the original reference cited by [1] did not state the number of individuals in the respiration chamber, or if the original reference was not obtainable. After applying these filters, 66 species from [1] remained as part of our analysis.

#### Merging intraspecific datasets

For some species, multiple datasets provided raw data suitable for estimating a scaling exponent. Often, these data came from experiments conducted at different temperatures. In these instances, raw data were combined following temperature correction (see following section) to estimate a single scaling exponent value across various temperatures and studies using the relationship, $\log_{10}(Y) = \log_{10}(a) + b \log_{10}(M) + g\,S$ where $a$, $b$, $c$, and $g$ are estimated parameters, and $S$ is a dummy variable allowing for a fixed effect of study intended to account for other differences among studies (e.g., different feeding or holding conditions prior to experimentation). If different scaling exponents were available for the same species (e.g., from different studies),we averaged these to produce a single exponent estimate for the species, weighting each estimate by the inverse of its standard error. Scaling exponents from previous studies were only used for unitary data. All exponents from grouping studies were estimated directly from raw data.

#### Temperature correction for cross-species and cross-study comparisons

Prior to cross-species comparisons shown in Figures 1-4 and estimate of intraspecific scaling exponents using data from experiments conducted at different temperatures (see previous section), we corrected metabolic rates of ectothermic organisms to 37 C using the Boltzmann-Arrhenius correction [2]:

$$Y(T = 37 \text{ C}) = Y(T) \exp\left[\frac{E_a}{k_b}\left(\frac{1}{T} - \frac{1}{37 + 273.15}\right)\right], \tag{1}$$

where $Y(T)$ is the reported metabolic rate estimate, $T$ is body temperature in Kelvin, which we assume to be equal to ambient temperature reported in the original study, $k_b$ is Boltzmann's constant, and $E_a$ is activation energy of the respiratory complex, for which we use a reference value of 0.63 electron volts (eV) [2] (our results were insensitive to changes in the value of $E_a$ within the biologically plausible range [3]).

#### Quantifying food availability and oxygen limitation

To determine whether the relationship between whole-group metabolic rate and group size was affected by potential effects of resource availability, we sought to quantify two possible forms of resource limitation. Firstly, the availability of oxygen and the buildup of respiratory byproducts such as $CO_2$ can affect respiration rates [4, 5]. This was relevant for our study because, in a closed chamber of fixed volume, larger groups would be expected to deplete oxygen and accumulate $CO_2$ faster than smaller ones. If animals reduce their metabolic rate under hypoxia or an excess of ambient $CO_2$, this could produce an apparent decrease in per-capita metabolic rate with group size. To account for this, we sought to determine whether each study provided evidence that oxygen was not limiting during respirometry. We concluded that oxygen limitation did not occur if a study (1) used an open or flow-through respirometry system, or intermittently flushed the system between measurement periods; or (2) used a closed system, but demonstrated that oxygen concentration remained above 80% of its initial value, or oxygen uptake rate showed no decline over the trial or the authors reported only respiration rates recorded prior to hypoxia-related declines in respiration. For $CO_2$, we additionally recorded whether closed systems included a $CO_2$ absorbent (e.g., soda lime, or sodium hydroxide on an asbestos carrier). Studies that did not meet criteria for low risk of oxygen limitation were classified as ambiguous. Of the 72 species for which measurements of metabolic rates from grouping experiments were available, 52 provided evidence that met our criteria for absence of oxygen limitation. We then compared scaling exponents between studies that lacked oxygen limitation and those with ambiguous evidence and found no difference in scaling exponent (Table S1).

A second possible source of resource limitation is through food availability. Feeding induces well-studied effects on metabolic rate due to the metabolic cost of digestion and related physiological processes (specific dynamic action, [6]). If individuals in larger groups had systematically less access to food, this could induce a reduced per-capita metabolic rate in larger groups [7] or there could be an interaction between direct effects of grouping and group size-dependent resource limitation [8]. Feeding protocols varied widely among studies, but could be broadly divided into three categories: studies that provided food prior to and during respirometry (fed-fed), studies that provided food prior to but not during respirometry (fed-fasted), and studies in which animals were fasted prior to and during respirometry (fasted-fasted). Using the methods provided in each study, we assigned each study to one of these three groups. There was no significant difference in scaling exponents between studies that fed animals prior to and during experiments, those that fed animals only prior to experiments, and those that starved animals prior to and during experiments Table S1.

#### Other sensitivity analyses

We conducted additional sensitivity analyses to test whether the observed relationship between group size and metabolic rate was driven by particular groups of organisms. First, colony-level metabolic rate in eusocial insects is already known to scale allometrically with colony mass in at least some species [9, 10]. We therefore repeated the analysis excluding eusocial insects and found no significant change in mean exponent (Table S1). Second, endotherms and ectotherms differ in how grouping could affect metabolic rate. In endotherms, huddling at cold temperatures can reduce each individual’s heat loss and associated metabolic cost of thermoregulatory heat production, whereas during huddling, ectotherms may experience higher temperatures and, as a result, higher metabolic rates in larger groups. We therefore fit separate models for endotherms and ectotherms to test whether the scaling exponent differed between them and found no significant difference in the value of $b$ between these groups (Table S1).

To evaluate whether the mean scaling exponent of grouping and unitary studies was sensitive to the inclusion of specific species or small sets of species, we performed a leave-k-out cross-validation procedure with $k = 1$ and $k = 5$ species (Fig. S1). For $k = 1$, we re-estimated the mean value of $b$ and its confidence interval for grouping and unitary species leaving each individual study out. For $k = 5$, we re-estimated the mean value of $b$ 10,000 times, with each iteration omitting five species at random. In each cross-validation iteration, we tested the exponents of unitary and group organisms against isometry ($\mathrm{b} = 1$). In every refit, both grouping and unitary exponents remained significantly below 1 (Fig. S1), showing that the inference that metabolism scales sublinearly with body mass (unitary) or group mass (grouping) does not depend on data from any single study or small subset of studies.

#### Assignment of other traits for grouping species

**Obligate group-living versus facultative grouping.** Obligate group-living species such as eusocial insects often form colonies with high inter-individual relatedness, and have long been argued to be under selection at the colony scale [11], Moreover, past studies of metabolic scaling in eusocial insects have postulated that sublinear scaling might arise from selection at the colony scale [10, 12]. To test whether such species exhibit different scaling relationships between whole-group metabolic rate and group size, we classified each species in our study with a social designation describing whether individuals in the wild effectively live only in groups (henceforth, obligate group-living species), or whether group formation is facultative and can be impermanent (henceforth, facultative grouping species). To make assignments, we performed species-specific literature searches in Google Scholar that combined the species name with terms including “unitary,” “solitary,” “social,” “sociality,” “group living,” “group forming,” “aggregation,” “collective,” “gregarious,” “colonial,” “communal,” “eusocial,” “schooling,” “shoaling,” “flocking,” “social organization,” “social system”, “obligate”, and ”facultative.” We classified species as obligate group-living if both sexes virtually always live in groups as adults. Species were classified as facultatively grouping when sociality was flexible, such that individuals formed groups intermittently, during particular life stages or seasons, or depending on environmental or social conditions, but were solitary in other contexts. We supplemented these searches with forward citation searching and prioritized primary literature providing the most direct and current information needed to classify each species. Where available, classifications were cross-checked against Handbook of the Mammals of the World [13] for mammals and BIRDBaSE [14] for birds. For one fish species, we used the grouping classification reported in the supporting dataset from [15].

**Degree of Physical integration.** Species differ in how physically connected their members are, which may affect the mechanisms by which metabolic rates are regulated. We therefore assigned each species to one of three categories of physical integration, based on descriptions in the original reference from which metabolic rate data was obtained. Individuals were classified as fully integrated if they were physically fused by shared tissue. Such species included colonial ascidians (tunicates) and corals. Species were classified as partially integrated if, in the study from which data were derived, individuals were in physical contact with one another during respirometry experiments but not physically connected. Huddling animals were included in this category. Finally, individuals were classified as non-integrated if they were not assigned to either of the other categories (all other species/studies).

**Division of labor and physical polyphenism.** Polyphenism and division of labor has been hypothesized as a mechanism that can affect metabolic scaling exponents in eusocial species (e.g., [16]). To test whether species exhibiting division of labor associated with polyphenism exhibited different scaling exponents than did species that lack this characteristic, we use a binary classification to categorize whether each species exhibited polyphenism associated with division of labor. We used morphology as this criterion, such that species whose group members are polymorphic (i.e., shows physically distinct castes) were classified as having division of labor, whereas monomorphic species were classified as lacking this characteristic. There was no significant difference in scaling exponent between species that did and did not display polyphenism-associated division of labor (Table S1).

#### Accounting for phylogenetic relationships

To account for the possibility that similarities and differences in metabolic scaling among species could be influenced by the phylogenetic relatedness among species, we sought to control for phylogenetic relationships in our statistical analyses. To do so, we first created a phylogenetic tree spanning the metazoan species represented in our data. To build the phylogeny, we used a “supertree” approach, which involves resolving disagreements between many published phylogenetic trees and joining them by their common extant species and ancestral nodes to create a single maximally-supported phylogenetic tree [17, 18]. First, we resolved differences in nomenclature between our data sources and the species names in the Open Tree of Life [19]. Then, we queried a large set of published, time-calibrated phylogenetic trees using the ‘datelife’ R package [20], finding all trees that include at least two of the species in our dataset. From this set of time-calibrated subtrees, we created a median summary time-calibrated tree (“datelife_result_median” function from the ‘datelife’ package). Then, we used the ‘rtol’ R package interface to the Open Tree of Life API (V3.1.1, [19, 21]) to create an uncalibrated subtree containing the metazoan species in our dataset that are not represented in the time-calibrated tree. The resulting phylogeny is not time-calibrated, meaning that tree branch lengths between species accurately reflect hypothesized relative relationships but do not meaningfully represent absolute evolutionary relatedness or inferred genetic distance. To combine the two trees which include non-overlapping species, we then joined the two trees using their common inferred ancestral nodes and placing undated nodes at evenly spaced intervals between dated nodes (using the ‘bladj’ method in the “tree_add_dates” function in the `datelife` package.

#### Statistical analyses

All statistical analyses were conducted in `R` [22]. For all analyses in which we compared metabolic rates or metabolic scaling exponents among different partitions of the data (e.g., unitary vs. facultative grouping vs. obligate group-living), we controlled for phylogenetic non-independence among species using phylogenetic generalized least squares [23, 24]. We assumed a Brownian-motion model of trait evolution, and estimated Pagel’s $\lambda$ to quantify the effect of phylogeny on residual covariance. Pagel’s $\lambda$ was inferred through maximum likelihood, treating the scaling exponent, $b$, as the trait of interest and fitting other model parameters using generalized least squares through the “gls” function with the `nlme` package in `R` over a grid of Pagel’s $\lambda$ values, and then finally selecting the model that minimized the negative log-likelihood of the data. This inferred maximum likelihood value of $\lambda = 0.24$ was used in all other analyses.

#### Figure design

Figure color scheme was designed with `MetBrewer` [25] and icons developed with `rphylopic` [26] in `R`.

### Supplementary text

#### Sublinear scaling of whole-group metabolic rate with group size is not a statistical or methodological artifact

To ensure that the sublinear scaling of whole-group metabolic rate was a biologically meaningful effect and not an artifact of either the design of respirometry experiments or statistical analysis, we performed additional analyses to rule out alternative explanations for this pattern in addition to those described in Table S1. Firstly, because the relationship between metabolic rate and body mass of individual organisms is concave-down (i.e., because $y = am^b$, with $0 < b < 1$), groups with greater variability in body mass should be expected to have lower whole-group metabolic rates than would a group with the same total mass, but lower among-individual variability in mass due to Jensen’s inequality (see *Scaling expressions and within-group variation in mass* below). Thus, if larger groups have systematically larger variation in body mass, one would expect whole-group metabolic rate to scale sublinearly with group mass. However, we found no such correlation between within-group variability in body mass, quantified by the stanard deviation in body mass, $\sigma_m$, and group size. A random effects model of the form $\sigma_m = \gamma_0 + \gamma_1 N + S + \epsilon$, where $\gamma_i$ are fixed effects coefficients, $N$ is group size, and $S$ is a random intercept that differs by species, and $\epsilon$ is a normally-distributed error term, indicated no significant effect of group size on the standard deviation of individual body mass within groups ($\gamma_1 = -1.9 \times 10^{-6}$; 95% CI $[-6.0 \times 10^{-5}, 5.7 \times 10^{-5}]$, $p = 0.95$).

Similarly, a positive correlation between group size and average body mass of individuals within a group could cause larger groups to have systematically lower per-capita metabolic rates, simply because larger individuals have lower mass-specific metabolic rates than do smaller individuals. Because studies used in our analysis involved experimentally constructed groups, most studies sought to construct groups in a way that limited differences in body size composition among groups of different sizes. Although many studies did not report average mass of individuals within groups, we wished to test for correlations between group size and individual's body sizes to determine whether such correlations existed in studies that reported the data required for this analysis. To test this, we used studies of 21 species that provided mean body mass of individuals in groups of different sizes, and fit a model of the form $\overline{m} = \kappa_0 + \kappa_1 N + S + \epsilon$, where $\kappa_i$ are fixed effects coefficients, $N$ is group size, and $S$ is a random intercept that differs by species and study, and $\epsilon$ is a normally-distributed error term. While this analysis revealed a significant effect of group size on mean body size ($p = 0.023$), this effect was weak ($\kappa_1 = 0.050$). Moreover, this effect was driven by a single study [27], and was no longer significant when this study was excluded from the analysis ($p = 0.37$). Excluding this study and repeating all of the analyses presented in Table S1 did not change the qualitative conclusions of any of these analyses.

#### Scaling expressions and within-group variation in mass

Here, we examine the effect of variation in body masses of group members on whole-group metabolic rate. Define whole-group metabolic rate as the sum of metabolic rates of individuals within the group: i.e., $Y = \sum_{i=1}^{N} y_i$. If individuals were metabolically independent, standard body-size scaling of individual metabolic rates would give, $Y = a \sum_{i=1}^{N} m_i^b$. Suppose $m_i$ follows a distribution, $F(m_i)$ with mean, $\overline{m}$ and variance, $\sigma^2 = \frac{1}{N} \sum_{i=1}^{N} (m_i - \overline{m})^2$. Taylor expansion of the sum gives

$$Y = a \sum_{i=1}^{N} m_i^b = a\overline{m}^b \sum_{i=1}^{N} \left( \frac{m_i}{\overline{m}} \right)^b \tag{S1}$$

$$= a\overline{m}^b \sum_{i=1}^{N} \left[ 1 + b \frac{m_i - \overline{m}}{\overline{m}} + \frac{b(b-1)}{2} \left( \frac{m_i - \overline{m}}{\overline{m}} \right)^2 + O(\delta^3) \right], \tag{S2}$$

where $\delta = (m_i - \overline{m})/\overline{m}$ and $O(\delta^3)$ denotes terms of third order and higher. Taking the expectation over the distribution of $m_i$ and expressing the result up to second order gives

$$\mathbb{E}(Y) \approx a\overline{m}^b N \left[ 1 + \frac{b(b-1)}{2} \frac{\sigma^2}{\overline{m}^2} \right]. \tag{S3}$$

Because $0 < b < 1$, the second order term in Equation (S3) is negative, implying that when members of a group vary in body mass, increasing variance in body mass within a group results in a lower average metabolic rate relative to a group of uniform mass (i.e., a group with $\sigma^2 = 0$).

### S2. Supporting analyses

**Table S1** Estimated metabolic scaling exponents ($b$) overall and by trait level. $F$ and $p$ test for differences in $b$ among the levels of each trait. Degrees of freedom differ for the feeding analysis because some studies did not provide sufficient data to determine feeding conditions.

| Model | Level | $n$ | $b$ | SE | 95% CI | $F$ | $p$ |
|---|---|---|---|---|---|---|---|
| Grand mean | All | 177 | 0.79 | 0.04 | [0.71, 0.86] | | |
| Unitary vs. grouping | group | 72 | 0.76 | 0.04 | [0.68, 0.85] | $F_{1,175} = 1.76$ | 0.19 |
| | unitary | 105 | 0.81 | 0.04 | [0.73, 0.88] | | |
| Unitary vs. grouping[a] | group | 62 | 0.76 | 0.04 | [0.67, 0.84] | $F_{1,155} = 2.47$ | 0.12 |
| | unitary | 95 | 0.81 | 0.04 | [0.73, 0.89] | | |
| Social state | facultative | 34 | 0.80 | 0.05 | [0.70, 0.91] | $F_{2,174} = 1.84$ | 0.16 |
| | obligate | 38 | 0.73 | 0.05 | [0.64, 0.83] | | |
| | unitary | 105 | 0.81 | 0.04 | [0.73, 0.89] | | |
| Physical integration | none | 28 | 0.70 | 0.08 | [0.54, 0.87] | $F_{2,69} = 0.37$ | 0.69 |
| | partial | 24 | 0.72 | 0.10 | [0.52, 0.93] | | |
| | full | 20 | 0.79 | 0.08 | [0.64, 0.94] | | |
| Thermy | ectotherm | 52 | 0.75 | 0.06 | [0.63, 0.87] | $F_{1,70} = 0.05$ | 0.82 |
| | endotherm | 20 | 0.72 | 0.12 | [0.48, 0.97] | | |
| Division of labor | absent | 12 | 0.74 | 0.09 | [0.56, 0.91] | $F_{1,70} = 0.04$ | 0.85 |
| | present | 60 | 0.75 | 0.06 | [0.62, 0.88] | | |
| $O_2$ limitation | not limited | 52 | 0.76 | 0.06 | [0.63, 0.88] | $F_{1,70} = 0.20$ | 0.65 |
| | limited | 20 | 0.73 | 0.08 | [0.57, 0.88] | | |
| Feeding state | fasted-fasted | 28 | 0.73 | 0.07 | [0.58, 0.87] | $F_{2,62} = 0.43$ | 0.66 |
| | fed-fasted | 23 | 0.73 | 0.08 | [0.57, 0.88] | | |
| | fed-fed | 14 | 0.81 | 0.09 | [0.62, 0.99] | | |
| Eusocial insects | other grouping | 62 | 0.75 | 0.06 | [0.63, 0.87] | $F_{1,70} = 0.01$ | 0.93 |
| | eusocial insects | 10 | 0.74 | 0.12 | [0.51, 0.97] | | |

[a] Excluding eusocial insects.

**Table S2** Constants and unit conversions used to standardize metabolic rates and body masses.

| Quantity | Value | Units | Reference |
| --- | --- | --- | --- |
| *Physical and biological constants* | | | |
| Boltzmann's constant, $k_b$ | $8.61733 \times 10^{-5}$ | $\text{eV K}^{-1}$ | [28] |
| Mean activation energy, $E_a$ | 0.63 | eV | [2] |
| *Energetic equivalents* | | | |
| Caloric equivalent of $CO_2$ | 25.2 | $\text{J mL}^{-1}$ $CO_2$ | [29], assuming RQ = 0.8 |
| Caloric equivalent of $O_2$ | 20.1 | $\text{J mL}^{-1}$ $O_2$ | [30] |
| Energy per mass $O_2$ | 14.06[a] | $\text{J mg}^{-1}$ $O_2$ | Derived from [30] |
| *Gas volumes and densities* | | | |
| Density of $O_2$ | 1.43 | $\text{mg mL}^{-1}$ | [30] |
| Density of $CO_2$ | 1.96 | $\text{mg mL}^{-1}$ | STP |
| Molar volume of $O_2$ | 22,400 | $\text{mL mol}^{-1}$ | Ideal gas at STP |
| Amount of $O_2$ per mL | 0.0446 | $\text{mmol mL}^{-1}$ | [30] |
| *Mass and tissue conversions* | | | |
| Wet mass : dry mass | 6.5[b] | $\text{g g}^{-1}$ | [30] |
| Wet mass : protein mass | 150 | $\text{g g}^{-1}$ | [31] |
| Tissue density | 1 | $\text{g mL}^{-1}$ | Assumed (water) |

[a]Calculated as 20.1 $\text{J mL}^{-1}$ / 1.43 $\text{mg mL}^{-1}$. [b]Midpoint of the 3–10 range given by [30].

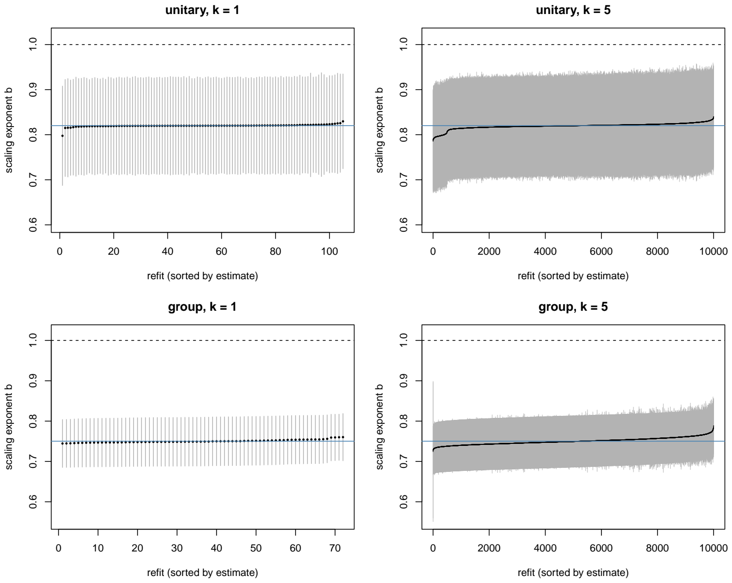


**Fig. S1 Leave-k-out sensitivity analysis of metabolic scaling exponents for unitary (top) and group (bottom) organisms.** Analyses were conducted using a linear mixed effects model with phylogenetic correction as described in Materials and Methods section *Statistical analyses*, after leaving out exponent estimates for $k$ randomly selected species. Dashed lines mark isometry (b = 1) **Left:** leave-one-out (k = 1); each of the refits leaves out one species’ exponent estimate. Mean estimates are sorted by mean value of $b$. Points show estimated mean $b$ and gray bars indicate 95% CI; the blue line is the estimated mean value of $b$ over the entire dataset. **Right:** leave-five-out (k = 5) for 10,000 refits, each omitting a random set of five species’ b estimates. Symbols as in left panels. In every refit, b remained significantly below 1 for both unitary and group organisms, so the rejection of isometry is not driven by any single measurement or small set of measurements.

**Table S3**: Species traits and body mass for grouping species.

| Species | Study | Phylum | Thermy | Eusocial insect | Social state | Raw reported | $O_2$ limited | Fed vs. fasted | PI | DOL | $DOL_{ng}$ | Body mass (g) | Mass subject | Mass type | Mass ref. |
|---|---|---|---|---|---|---|---|---|---|---|---|---|---|---|---|
| *Acipenser transmontanus* | [32] | Chordata | ectotherm | 0 | facultative | 1 | 0 | fasted | 0 | 2 | 0 | 550 | individual | wet | [33] |
| *Agalma okenii* | [34] | Cnidaria | ectotherm | 0 | obligate | 1 | 1 | fasted | 2 | 2 | 2 | | | | |
| *Alcyonium siderium* | [35] | Cnidaria | ectotherm | 0 | obligate | 1 | 1 | fasted | 2 | 0 | 0 | | | | |
| *Alosa sapidissima* | [36] | Chordata | ectotherm | 0 | obligate | 1 | 0 | fasted | 0 | 2 | 0 | 22 | individual | wet | [36] |
| *Anabas testudineus* | [37] | Chordata | ectotherm | 0 | obligate | 1 | 0 | fasted | 0 | 2 | 0 | 19.59 | individual | wet | [38–40] |
| *Apis mellifera* | [41] | Arthropoda | ectotherm | 1 | obligate | 1 | 1 | fasted | 0 | 2 | 2 | 0.09416 | individual | wet | [42] |
| *Apodemus agrarius* | [43] | Chordata | endotherm | 0 | facultative | 1 | 0 | fed | 1 | 2 | 0 | 39 | individual | wet | [44] |
| *Apodemus flavicollis* | [45] | Chordata | endotherm | 0 | facultative | 1 | 1 | fed | 1 | 2 | 0 | 50 | individual | wet | [44] |
| *Armadillidium vulgare* | [46] | Arthropoda | ectotherm | 0 | facultative | 1 | 1 | NA | 2 | 2 | 2 | 0.04806 | individual | wet | [47] |
| *Athorybia rosacea* | [31] | Cnidaria | ectotherm | 0 | obligate | 0 | 1 | fasted | 2 | 2 | 2 | | | | |
| *Botrylloides simodensis* | [48] | Chordata | ectotherm | 0 | obligate | 1 | 0 | fasted | 2 | 0 | 0 | 0.239 | individual | wet | [49] |
| *Camponotus fulvopilosus* | [50] | Arthropoda | ectotherm | 1 | obligate | 1 | 0 | fasted | 0 | 2 | 2 | 0.032765 | individual | wet | [50] |
| *Camponotus fulvopilosus* | [51] | Arthropoda | ectotherm | 1 | obligate | 1 | 1 | fasted | 0 | 2 | 2 | 0.032765 | individual | wet | [50] |
| *Camponotus rufipes* | [52] | Arthropoda | ectotherm | 1 | obligate | 1 | 0 | fed | 0 | 2 | 2 | 0.0033003 | individual | dry | [52] |
| *Camptoplites bicornis* | [53] | Bryozoa | ectotherm | 0 | obligate | 1 | 1 | fasted | 2 | 2 | 2 | 0.072 | colony | dry | [53] |
| *Carassius auratus* | [54] | Chordata | ectotherm | 1 | facultative | 1 | 0 | fasted | 0 | 2 | 0 | 18.8 | individual | wet | [55] |
| *Cephalotes depressus* | [52] | Arthropoda | ectotherm | 1 | obligate | 1 | 0 | fed | 0 | 2 | 2 | 0.0033003 | individual | wet | [52] |
| *Channa punctata* | [56] | Chordata | ectotherm | 0 | facultative | 1 | 0 | fed | 0 | 2 | 0 | 0.32 | individual | wet | [57] |
| *Clava multicornis* | [58] | Cnidaria | ectotherm | 0 | obligate | 1 | 1 | fed | 2 | 2 | 2 | 0.005 | colony | dry | [58] |
| *Clethrionomys glareolus* | [59] | Chordata | endotherm | 0 | facultative | 1 | 0 | fed | 1 | 2 | 0 | 21.7 | | | |
| *Colius colius* | [60] | Chordata | endotherm | 0 | obligate | 1 | 0 | fed | 1 | 2 | 0 | 64 | individual | wet | [44] |
| *Colius striatus* | [61] | Chordata | endotherm | 0 | obligate | 1 | 0 | fasted | 1 | 2 | 0 | 80 | individual | wet | [44] |
| *Cristatella mucedo* | [62] | Bryozoa | ectotherm | 0 | obligate | 1 | 0 | fed | 2 | 0 | 0 | | | | |
| *Cryptomys damarensis* | [63] | Chordata | endotherm | 0 | facultative | 1 | 0 | fed | 1 | 2 | 0 | 153.25 | individual | wet | [64] |
| *Cryptomys hottentotus* | [63] | Chordata | endotherm | 0 | obligate | 1 | 0 | fed | 1 | 2 | 0 | 153 | individual | wet | [44] |
| *Daphnia ambigua* | [65] | Arthropoda | ectotherm | 0 | facultative | 1 | 1 | fed during | 0 | 2 | 0 | $1.39 \times 10^{-5}$ | individual | dry | [66] |
| *Daphnia magna* | [67] | Arthropoda | ectotherm | 0 | facultative | 1 | 0 | fed during | 0 | 2 | 0 | 0.0001524 | individual | dry | [66] |
| *Daphnia pulex* | [67] | Arthropoda | ectotherm | 0 | facultative | 1 | 0 | fed during | 0 | 2 | 0 | $3.23 \times 10^{-5}$ | individual | dry | [66] |

Continued on next page

Table S3 (continued)

| Species | Study | Phylum | Thermy | Eusocial insect | Social state | Raw reported | $O_2$ limited | Fed vs. fasted | PI | DOL | $DOL_{ng}$ | Body mass (g) | Mass subject | Mass type | Mass ref. |
|---|---|---|---|---|---|---|---|---|---|---|---|---|---|---|---|
| *Dendronephthya* | [68] | Cnidaria | ectotherm | 0 | obligate | 1 | 0 | fed during | 2 | 2 | 2 | | | | |
| *Didemnum molle* | [69] | Chordata | ectotherm | 0 | obligate | 1 | 0 | fed | 2 | 0 | 0 | 0.05 | colony | dry | [69] |
| *Diphyes dispar* | [31] | Cnidaria | ectotherm | 0 | obligate | 0 | 1 | fasted | 2 | 2 | 2 | 0.0032 | individual | wet | [70] |
| *Efflatounaria* | [68] | Cnidaria | ectotherm | 0 | obligate | 1 | 0 | fed during | 2 | 0 | 0 | | | | |
| *Electra pilosa* | [71] | Bryozoa | ectotherm | 0 | obligate | 1 | 0 | fasted | 2 | 0 | 0 | | | | |
| *Elliptio complanata* | [72] | Mollusca | ectotherm | 0 | facultative | 1 | 1 | fed | 0 | 2 | 0 | 0.937 | individual | dry | [72] |
| *Erthesina fullo* | [73] | Arthropoda | ectotherm | 0 | facultative | 1 | 0 | fasted | 1 | 2 | 0 | | | | |
| *Eutricha capensis* | [74] | Arthropoda | ectotherm | 0 | facultative | 1 | 0 | fed | 0 | 2 | 0 | 5.4 | individual | wet | [74] |
| *Formica cunicularia* | [75] | Arthropoda | ectotherm | 1 | obligate | 1 | 0 | fasted | 0 | 2 | 2 | 0.00152 | individual | dry | [76] |
| *Fredericella sultana* | [62] | Bryozoa | ectotherm | 0 | obligate | 1 | 0 | fed | 2 | 0 | 0 | 0.000037 | individual | dry | |
| *Glossogobius giuris* | [27] | Chordata | ectotherm | 0 | facultative | 1 | 0 | fasted | 0 | 2 | 0 | 15 | individual | wet | [77] |
| *Heterocephalus glaber* | [78] | Chordata | endotherm | 0 | obligate | 1 | 0 | NA | 1 | 2 | 2 | 80 | individual | wet | [44] |
| *Heterocephalus glaber* | [79] | Chordata | endotherm | 0 | obligate | 1 | 0 | fed | 1 | 2 | 2 | 80 | individual | wet | [44] |
| *Hippoporina indica* | [80] | Bryozoa | ectotherm | 0 | obligate | 1 | 0 | fasted | 2 | 2 | 2 | 0.000025 | individual | wet | [80] [80] |
| *Isosecuriflustra tenuis* | [53] | Bryozoa | ectotherm | 0 | obligate | 1 | 1 | fasted | 2 | 2 | 2 | 0.11 | colony | dry | [53] |
| *Kymella polaris* | [53] | Bryozoa | ectotherm | 0 | obligate | 1 | 1 | fasted | 2 | 2 | 2 | 0.065 | colony | dry | [53] |
| *Latrodectus hasselti* | [81] | Arthropoda | ectotherm | 0 | facultative | 1 | 0 | fed | 0 | 0 | 0 | 0.0035397 | individual | wet | [82] |
| *Leiobunum aurugineum* | [83] | Arthropoda | ectotherm | 0 | facultative | 1 | 0 | fasted | 0 | 2 | 0 | 0.091 | individual | wet | [83] |
| *Ligia exotica* | [46] | Arthropoda | ectotherm | 0 | facultative | 1 | 1 | NA | 0 | 2 | 0 | 0.7 | individual | wet | [84] |
| *Lophopus crystallinus* | [62] | Bryozoa | ectotherm | 0 | obligate | 1 | 0 | fed | 2 | 0 | 0 | | | | |
| *Marmosa elegans* | [85] | Chordata | endotherm | 0 | facultative | 1 | 1 | NA | 1 | 2 | 0 | 20.1 | individual | wet | [86] |
| *Meriones unguiculatus* | [87] | Chordata | endotherm | 0 | obligate | 1 | 0 | fasted | 1 | 2 | 0 | 70 | individual | wet | [44] |
| *Metridium senile* | [88] | Cnidaria | ectotherm | 0 | facultative | 0 | 1 | NA | 1 | 0 | 0 | 3 | individual | wet | [89] |
| *Microtus arvalis* | [90] | Chordata | endotherm | 0 | facultative | 1 | 1 | fed | 1 | 2 | 0 | 50 | individual | wet | [44] |
| *Microtus oeconomus* | [91] | Chordata | endotherm | 0 | facultative | 1 | 0 | fed during | 1 | 2 | 0 | 60 | individual | wet | [44] |
| *Microtus townsendii* | [92] | Chordata | endotherm | 0 | facultative | 1 | 0 | fed during | 1 | 2 | 0 | 64.8 | individual | wet | [44] |
| *Mus musculus* | [93] | Chordata | endotherm | 0 | facultative | 1 | 0 | fed during | 1 | 2 | 2 | 3.25 | individual | wet | [94] |
| *Mus musculus* | [94] | Chordata | endotherm | 0 | facultative | 1 | 0 | fasted | 1 | 2 | 2 | 3.25 | individual | wet | [94] |
| *Mus musculus* | [95] | Chordata | endotherm | 0 | facultative | 1 | 0 | fed during | 1 | 2 | 2 | 3.25 | individual | wet | [94] [94] |

Continued on next page

Table S3 (continued)

| Species | Study | Phylum | Thermy | Eusocial insect | Social state | Raw reported | $O_2$ limited | Fed vs. fasted | PI | DOL | $DOL_{ng}$ | Body mass (g) | Mass subject | Mass type | Mass ref. |
|---|---|---|---|---|---|---|---|---|---|---|---|---|---|---|---|
| *Nasutitermes ephratae* | [96] | Arthropoda | ectotherm | 1 | obligate | 1 | 0 | fed during | 0 | 2 | 2 | 0.00529 | individual | wet | [97] |
| *Nephthea* | [68] | Cnidaria | ectotherm | 0 | obligate | 1 | 0 | fed during | 2 | 2 | 2 | | | | |
| *Octodon degus* | [85] | Chordata | endotherm | 0 | facultative | 1 | 1 | NA | 1 | 2 | 0 | 235 | individual | wet | [44] |
| *Odontomachus baueri* | [52] | Arthropoda | ectotherm | 1 | obligate | 1 | 0 | fed | 0 | 2 | 2 | 0.0152 | | dry | [52] |
| *Odontomachus bauri* | [52] | Arthropoda | ectotherm | 1 | obligate | 1 | 0 | fed | 0 | 2 | 0 | 0.0157825 | individual | wet | [98] |
| *Oncorhynchus mykiss* | [99] | Chordata | ectotherm | 0 | facultative | 1 | 0 | fed during | 0 | 2 | 0 | 26.95 | individual | wet | [100] |
| *Paramesopodopsis rufa* | [101] | Arthropoda | ectotherm | 0 | obligate | 1 | 0 | fed | 0 | 2 | 0 | 0.003 | individual | dry | [101] |
| *Paramesopodopsis rufa* | [102] | Arthropoda | ectotherm | 0 | obligate | 1 | 0 | fed | 0 | 2 | 0 | 0.003 | individual | dry | [101] |
| *Parastrachia japonensis* | [73] | Arthropoda | ectotherm | 0 | facultative | 1 | 0 | fasted | 1 | 2 | 0 | 0.175 | individual | wet | [73] |
| *Perdix perdix* | [103] | Chordata | endotherm | 0 | facultative | 1 | 0 | fasted | 1 | 2 | 0 | 600 | individual | wet | [44] |
| *Pheidole dentata* | [104] | Arthropoda | ectotherm | 1 | obligate | 1 | 0 | fed | 0 | 0 | 0 | $8.00 \times 10^{-5}$ | individual | dry | [76] |
| *Phyllotis darwini* | [85] | Chordata | endotherm | 0 | facultative | 1 | 1 | NA | 1 | 2 | 0 | 53.2 | individual | wet | [85] |
| *Plautia crossata* | [73] | Arthropoda | ectotherm | 0 | facultative | 1 | 0 | fasted | 1 | 2 | 0 | | | | |
| *Pocillopora damicornis* | [105] | Cnidaria | ectotherm | 0 | obligate | 1 | 0 | fed | 2 | 0 | 0 | | | | |
| *Pogonomyrmex californicus* | [106] | Arthropoda | ectotherm | 1 | obligate | 1 | 0 | fed during | 0 | 2 | 2 | 0.0017 | individual | dry | [76] |
| *Porcellionides pruinosus* | [46] | Arthropoda | ectotherm | 0 | facultative | 1 | 1 | NA | 0 | 2 | 0 | 0.00853 | individual | wet | [46] |
| *Rhabdomys pumilio* | [107] | Chordata | endotherm | 0 | facultative | 1 | 0 | fed | 1 | 2 | 0 | 53 | individual | wet | [44] |
| *Rosacea cymbiformis* | [1] | Cnidaria | ectotherm | 0 | obligate | | | | | | | | | | |
| *Salvelinus alpinus* | [108] | Chordata | ectotherm | 0 | facultative | 1 | 0 | fed during | 0 | 2 | 0 | 53.4 | | | [108] |
| *Sarcophyton* | [68] | Cnidaria | ectotherm | 0 | obligate | 1 | 0 | fed during | 2 | 2 | 2 | | | | |
| *Siderastrea siderea* | [109] | Cnidaria | ectotherm | 0 | obligate | 1 | 0 | fasted | 2 | 0 | 0 | | | | |
| *Simocephalus vetulus* | [110] | Arthropoda | ectotherm | 0 | facultative | 1 | | | 0 | 2 | 0 | $3.70 \times 10^{-5}$ | individual | dry | [66] |
| *Sminthopsis macroura* | [111] | Chordata | endotherm | 0 | facultative | 1 | 1 | fed | 1 | 2 | 0 | 28 | individual | wet | [44] |
| *Sminthopsis ooldea* | [111] | Chordata | endotherm | 0 | facultative | 1 | 1 | fed | 1 | 2 | 0 | 12.19 | individual | wet | [111] |
| *Stegodyphus dumicola* | [112] | Arthropoda | ectotherm | 0 | obligate | 1 | 0 | fasted | 0 | 0 | 0 | 0.13 | individual | wet | [112] |
| *Stenotarsus rotundus* | [113] | Arthropoda | ectotherm | 0 | facultative | 1 | | fasted | 1 | 2 | 0 | 0.0068 | individual | wet | [113] |
| *Sturnus vulgaris* | [114] | Chordata | endotherm | 0 | obligate | 1 | 0 | fasted | 1 | 2 | 0 | 78.7 | individual | wet | [83] |
| *Sulculeolaria quadrivalvis* | [31] | Cnidaria | ectotherm | 0 | obligate | 0 | 0 | fasted | 2 | 2 | 2 | | | | |
| *Xiphophorus helleri* | [115] | Chordata | ectotherm | 0 | facultative | 1 | 0 | fasted | 0 | 2 | 0 | 0.6 | individual | wet | [100] |

Continued on next page

Table S3 (continued)

| Species | Study | Phylum | Thermy | Eusocial insect | Social state | Raw reported | $O_2$ limited | Fed vs. fasted | PI | DOL | $DOL_{ng}$ | Body mass (g) | Mass subject | Mass type | Mass ref. |
|---|---|---|---|---|---|---|---|---|---|---|---|---|---|---|---|
| *Zacryptocerus depressus* | [52] | Arthropoda | ectotherm | 1 | obligate | 1 | 0 | fed | 0 | 2 | 2 | 0.0033 | | dry | [52] |

**Table S4**: Unitary species and source studies. Raw/reported: 1 = scaling exponent estimated from raw data; 0 = exponent reported by the source.

| Species | Phylum | Study | Raw/reported |
|---|---|---|---|
| *Acheta domesticus* | Arthropoda | [1] | 0 |
| *Aequorea victoria* | Cnidaria | [116] | 1 |
| *Aglantha digitale* | Cnidaria | [116] | 1 |
| *Anoplolepis steingroeveri* | Arthropoda | [50] | 1 |
| *Anthopleura elegantissima* | Cnidaria | [117] | 1 |
| *Anthopleura elegantissima* | Cnidaria | [118] | 1 |
| *Astyanax fasciatus* | Chordata | [119] | 1 |
| *Atta colombica* | Arthropoda | [50] | 1 |
| *Atta colombica* | Arthropoda | [120] | 1 |
| *Aurelia aurita* | Cnidaria | [116] | 1 |
| *Aurelia aurita* | Cnidaria | [121] | 1 |
| *Aurelia aurita* | Cnidaria | [122] | 1 |
| *Bos taurus* | Chordata | [123] | 0 |
| *Brachidontes demissus* | Mollusca | [124] | 0 |
| *Camponotus fulvopilosus* | Arthropoda | [50] | 1 |
| *Camponotus fulvopilosus* | Arthropoda | [51] | 1 |
| *Camponotus maculatus* | Arthropoda | [50] | 1 |
| *Canis familiaris* | Chordata | [1] | 0 |
| *Carassius auratus* | Chordata | [1] | 0 |
| *Carcinus maenus* | Arthropoda | [1] | 0 |
| *Catostomus commersonii* | Chordata | [1] | 0 |
| *Cavia porcellus* | Chordata | [1] | 0 |
| *Chrysaora hysoscella* | Cnidaria | [125] | 1 |
| *Clytia gregaria* | Cnidaria | [116] | 1 |
| *Clytia lomae* | Cnidaria | [116] | 1 |
| *Cyanea* | Cnidaria | [125] | 1 |
| *Cyanea* | Cnidaria | [116] | 1 |
| *Cyprideus torosa* | Arthropoda | [1] | 0 |
| *Cyprinus carpio* | Chordata | [1] | 0 |
| *Daption capense* | Chordata | [1] | 0 |
| *Dicyrtomina minuta* | Arthropoda | [1] | 0 |
| *Earleria cellularia* | Cnidaria | [116] | 1 |
| *Eciton hamatum* | Arthropoda | [50] | 1 |
| *Eperetmus typus* | Cnidaria | [116] | 1 |
| *Eurytium limosum* | Arthropoda | [1] | 0 |
| *Eutonina indicans* | Cnidaria | [116] | 1 |
| *Felis domesticus* | Chordata | [1] | 0 |
| *Folsomia nana* | Arthropoda | [1] | 0 |
| *Folsomia quadrioculata* | Arthropoda | [1] | 0 |
| *Formica rufa* | Arthropoda | [50] | 1 |
| *Fulmarus glacialoides* | Chordata | [1] | 0 |
| *Gonionemus vertens* | Cnidaria | [116] | 1 |
| *Homo sapiens* | Chordata | [1] | 0 |
| *Ictalurus nebulosus* | Chordata | [1] | 0 |
| *Ihlea racovitzai* | Chordata | [126] | 1 |
| *Isotomiella minor* | Arthropoda | [1] | 0 |
| *Isotomiella notabilis* | Arthropoda | [1] | 0 |

Continued on next page

Table S4 (continued)

| Species | Phylum | Study | Raw/reported |
|---|---|---|---|
| *Leiobunum aurugineum* | Arthropoda | [83] | 1 |
| *Lepidocyrtus lignorum* | Arthropoda | [1] | 0 |
| *Lepomis gibbosus* | Chordata | [1] | 0 |
| *Lepomis macrochirus* | Chordata | [1] | 0 |
| *Macoma balthica* | Mollusca | [1] | 0 |
| *Messor capensis* | Arthropoda | [50] | 1 |
| *Metridium dianthus* | Cnidaria | [118] | 1 |
| *Microtus agrestis* | Chordata | [1] | 0 |
| *Mnemiopsis leidyi* | Ctenophora | [1] | 0 |
| *Mulinia lateralis* | Mollusca | [1] | 0 |
| *Mus musculus* | Chordata | [93] | 1 |
| *Mya arenaria* | Mollusca | [1] | 0 |
| *Mytilus edulis* | Mollusca | [1] | 0 |
| *Nanomia bijuga* | Cnidaria | [31] | 0 |
| *Neotoma floridana* | Chordata | [1] | 0 |
| *Ochomonella chilensis* | Arthropoda | [1] | 0 |
| *Onychiurus armatus* | Arthropoda | [1] | 0 |
| *Onychiurus furcifer* | Arthropoda | [1] | 0 |
| *Oryctolagus cuniculus* | Chordata | [1] | 0 |
| *Ovis aries* | Chordata | [1] | 0 |
| *Pagodroma nivea* | Chordata | [1] | 0 |
| *Pegea confederata* | Chordata | [31] | 0 |
| *Peromyscus maniculatus* | Chordata | [1] | 0 |
| *Phalacrocorax aristotelis* | Chordata | [1] | 0 |
| *Phoracantha recurva* | Arthropoda | [1] | 0 |
| *Phoracantha semipunctata* | Arthropoda | [1] | 0 |
| *Phoxinus phoxinus* | Chordata | [1] | 0 |
| *Pisidium amnicum* | Mollusca | [1] | 0 |
| *Pisidium conventus* | Mollusca | [1] | 0 |
| *Pisidium henslowanum* | Mollusca | [1] | 0 |
| *Plecotus auritus* | Chordata | [1] | 0 |
| *Pogonomyrmex barbatus* | Arthropoda | [127] | 1 |
| *Pogonomyrmex rugosus* | Arthropoda | [127] | 1 |
| *Porcellio laevis* | Arthropoda | [1] | 0 |
| *Pugettia producta* | Arthropoda | [1] | 0 |
| *Rattus norvegicus* | Chordata | [1] | 0 |
| *Rhizostoma octopus* | Cnidaria | [125] | 1 |
| *Rhizostoma pulmo* | Cnidaria | [125] | 1 |
| *Rhizostoma pulmo* | Cnidaria | [122] | 1 |
| *Salmo trutta* | Chordata | [1] | 0 |
| *Salpa cylindrica* | Chordata | [128] | 1 |
| *Salpa thompsoni* | Chordata | [126] | 1 |
| *Salvelinus fontinalis* | Chordata | [1] | 0 |
| *Sarotherodon mossambicus* | Chordata | [1] | 0 |
| *Sciurus carolinensis* | Chordata | [1] | 0 |
| *Scrobicularia plana* | Mollusca | [129] | 0 |
| *Sesarma cinereum* | Arthropoda | [1] | 0 |
| *Sigmodon hispidus* | Chordata | [1] | 0 |
| *Silurus meridionalis* | Chordata | [1] | 0 |

Continued on next page

Table S4 (continued)

| Species | Phylum | Study | Raw/reported |
| --- | --- | --- | --- |
| *Solenopsis invicta* | Arthropoda | [130] | 1 |
| *Stomolophus meleagris* | Cnidaria | [131] | 1 |
| *Stomotoca atra* | Cnidaria | [116] | 1 |
| *Styela clava* | Chordata | [132] | 1 |
| *Styela plicata* | Chordata | [133] | 1 |
| *Sus scrofa* | Chordata | [1] | 0 |
| *Tachycineta bicolor* | Chordata | [1] | 0 |
| *Thalassoica antarctica* | Chordata | [1] | 0 |
| *Tomocerus flavescens* | Arthropoda | [1] | 0 |
| *Trachurus trachurus* | Chordata | [1] | 0 |
| *Transennella tantilla* | Mollusca | [1] | 0 |
| *Tringa tetanus* | Chordata | [1] | 0 |
| *Uca minax* | Arthropoda | [1] | 0 |
| *Uca pugilator* | Arthropoda | [1] | 0 |
| *Uca pugnax* | Arthropoda | [1] | 0 |
| *Vanessa urticae* | Arthropoda | [1] | 0 |
| *Veromessor pergandei* | Arthropoda | [50] | 1 |
| *Vonones ornata* | Arthropoda | [83] | 1 |
| *Glossogobius giuris* | Chordata | [27] | 1 |
| *Mus musculus* | Chordata | [94] | 1 |
| *Armadillidium vulgare* | Arthropoda | [1] | 0 |

### References


[1] Glazier, D.S.: Beyond the ‘3/4-power law’: variation in the intra- and interspecific scaling of metabolic rate in animals. Biological Reviews **80**(4), 611–662 (2005) https://doi.org/10.1017/S1464793105006834

[2] Gillooly, J.F., Brown, J.H., West, G.B., Savage, V.M., Charnov, E.L.: Effects of size and temperature on metabolic rate. science **293**(5538), 2248–2251 (2001)

[3] Clarke, A.: Is there a universal temperature dependence of metabolism? Functional Ecology **18**(2), 252–256 (2004)

[4] Majoe, M., N. Cook, C.: Wing-fanning as a model for behavioural plasticity and collective regulation in social insects. Insectes Sociaux, 1–18 (2026)

[5] Weidenmüller, A., Kleineidam, C., Tautz, J.: Collective control of nest climate parameters in bumblebee colonies. Animal Behaviour **63**(6), 1065–1071 (2002)

[6] Secor, S.M.: Specific dynamic action: a review of the postprandial metabolic response. Journal of Comparative Physiology B **179**(1), 1–56 (2009)

[7] Yashchenko, V., Fossen, E.I., Kielland, Ø.N., Einum, S.: Negative relationships

between population density and metabolic rates are not general. Journal of Animal Ecology **85**(4), 1070–1077 (2016) https://doi.org/10.1111/1365-2656.12515

[8] Estevens, R., Heinrichs, A.L., Ghedini, G.: Drivers of metabolic density-dependence: how resource availability and conspecific cues affect phytoplankton metabolism. Oikos **2026**, 12116 (2026) https://doi.org/10.1002/oik.12116

[9] Waters, J.S., Holbrook, C.T., Fewell, J.H., Harrison, J.F.: Allometric scaling of metabolism, growth, and activity in whole colonies of the seed-harvester ant pogonomyrmex californicus. The American Naturalist **176**(4), 501–510 (2010)

[10] Hou, C., Kaspari, M., Vander Zanden, H.B., Gillooly, J.F.: Energetic basis of colonial living in social insects. Proceedings of the National Academy of Sciences **107**(8), 3634–3638 (2010)

[11] Wilson, E.O., Hölldobler, B.: Eusociality: origin and consequences. Proceedings of the National Academy of Sciences **102**(38), 13367–13371 (2005)

[12] Shik, J.Z., Hou, C., Kay, A., Kaspari, M., Gillooly, J.F.: Towards a general life-history model of the superorganism: predicting the survival, growth and reproduction of ant societies. Biology Letters **8**(6), 1059 (2012)

[13] Wilson, D.E., Mittermeier, R.A. (eds.): Handbook of the Mammals of the World vol. 1–9. Lynx Edicions, Barcelona (2009–2019)

[14] Şekercioğlu, c.H., Kittelberger, K.D., *et al.*: Birdbase: A global dataset of avian biogeography, conservation, ecology and life history traits. Scientific Data **12**(1), 1558 (2025) https://doi.org/10.1038/s41597-025-05615-3

[15] Love, J., Nayak, A., Grassick, A.G., Kong, L.-W., Henry, E.G., Gil, M.A., Fahimipour, A.K., Pennell, M., Hein, A.M.: Evolutionary dynamics of collective behavior across the tree of ray-finned fishes. Proceedings of the National Academy of Sciences **123**(45), 2611720123 (2026) https://doi.org/10.1073/pnas.2611720123

[16] Pequeno, P.A., Glazier, D.S.: Divergent evolution of colony-level metabolic scaling in ants. Journal of Animal Ecology **94**(6), 1285–1293 (2025)

[17] Redelings, B.D., Holder, M.T.: A supertree pipeline for summarizing phylogenetic and taxonomic information for millions of species. PeerJ **5**, 3058 (2017) https://doi.org/10.7717/peerj.3058

[18] McTavish, E.J., Gerbracht, J.A., Holder, M.T., Iliff, M.J., Lepage, D., Rasmussen, P.C., Redelings, B.D., Reyes, L.L.S., Miller, E.T.: A complete and dynamic tree of birds. Proceedings of the National Academy of Sciences **122**(18), 2409658122 (2025) https://doi.org/10.1073/pnas.2409658122

https://www.pnas.org/doi/pdf/10.1073/pnas.2409658122

[19] OpenTreeOfLife, Redelings, B., Sanchez Reyes, L.L., Cranston, K.A., Allman, J., Holder, M.T., McTavish, E.J.: Open Tree of Life Synthetic Tree. Zenodo (2019). https://doi.org/10.5281/zenodo.3937741 . https://doi.org/10.5281/zenodo.3937741

[20] O'Meara, B., Sanchez-Reyes, L., Eastman, J., Heath, T., Wright, A., Schliep, K., Chamberlain, S., Midford, P., Harmon, L., Brown, J., Pennell, M., Alfaro, M., McTavish, E.: Datelife: Scientific Data on Time of Lineage Divergence for Your Taxa. (2024). R package version 0.6.9. https://doi.org/10.5281/zenodo.593938

[21] Michonneau, F., Brown, J.W., Winter, D.J.: rotl: an r package to interact with the open tree of life data. Methods in Ecology and Evolution **7**(12), 1476–1481 (2016) https://doi.org/10.1111/2041-210X.12593

[22] R Core Team: R: A Language and Environment for Statistical Computing. R Foundation for Statistical Computing, Vienna, Austria (2026). https://doi.org/10.32614/R.manuals . R Foundation for Statistical Computing. https://www.R-project.org/

[23] Freckleton, R.P., Harvey, P.H., Pagel, M.: Phylogenetic analysis and comparative data: A test and review of evidence. The American Naturalist **160**(6), 712–726 (2002) https://doi.org/10.1086/343873

[24] Revell, L.J.: Phylogenetic signal and linear regression on species data. Methods in Ecology and Evolution **1**(4), 319–329 (2010) https://doi.org/10.1111/j.2041-210X.2010.00044.x

[25] Mills, B.R.: MetBrewer: Color Palettes Inspired by Works at the Metropolitan Museum of Art. (2022). R package version 0.2.0. https://CRAN.R-project.org/package=MetBrewer

[26] Gearty, W., Jones, L.A.: rphylopic: An r package for fetching, transforming, and visualising phylopic silhouettes. Methods in Ecology and Evolution **14**(11), 2700–2708 (2023) https://doi.org/10.1111/2041-210X.14221

[27] Singh, O., Munshi, J.D.: Oxygen uptake in relation to body weight, respiratory surface area and group size in a freshwater goby, glossogobius giuris (ham.). In: Proc. Indian Natn. Sci. Acad. B, vol. 51, pp. 33–40 (1985)

[28] Mohr, P.J., Newell, D.B., Taylor, B.N., Tiesinga, E.: Codata recommended values of the fundamental physical constants: 2022. Journal of Physical and Chemical Reference Data **54**(3), 033105 (2025)

[29] Weir, J.d.V.: New methods for calculating metabolic rate with special reference to protein metabolism. The Journal of physiology **109**(1-2), 1–9 (1949)

[30] Peters, R.H.: The Ecological Implications of Body Size. Cambridge Studies in Ecology, vol. 2, p. 329. Cambridge University Press, Cambridge (1983)

[31] Biggs, D.C.: Respiration and ammonium excretion by open ocean gelatinous zooplankton1. Limnology and Oceanography **22**(1), 108–117 (1977) https://doi.org/10.4319/lo.1977.22.1.0108 . Accessed 2026-06-16

[32] Ruer, P.M., Cech, J.J., Doroshov, S.I.: Routine metabolism of the white sturgeon, Acipenser transmontanus: Effect of population density and hypoxia. Aquaculture **62**(1), 45–52 (1987) https://doi.org/10.1016/0044-8486(87)90183-9 . Accessed 2026-06-16

[33] Thomas, S.L., Piedrahita, R.H.: Oxygen consumption rates of white sturgeon under commercial culture conditions. Aquacultural Engineering **16**(4), 227–237 (1997) https://doi.org/10.1016/S0144-8609(97)81775-X . Accessed 2026-06-16

[34] Biggs, D.C.: Nutritional ecology of *Agalma okeni* and other siphonophores from the epipelagic western North Atlantic Ocean. PhD thesis, Massachusetts Institute of Technology and Woods Hole Oceanographic Institution (1976). https://doi.org/10.1575/1912/1293

[35] Sebens, K.P.: Coelenterata. In: Pandian, T.J., Vernberg, F.J. (eds.) Animal Energetics, Volume 1: Protozoa Through Insecta, pp. 55–120. Academic Press, New York (1987). https://doi.org/10.1016/b978-0-12-544791-1.50007-8

[36] Ross, R.M., Backman, T.W.H., Limburg, K.E.: Notes: Group-Size-Mediated Metabolic Rate Reduction in American Shad. Transactions of the American Fisheries Society **121**(3), 385–390 (1992) https://doi.org/10.1577/1548-8659(1992)121⟨0385:NGMRRI⟩2.3.CO;2 . Accessed 2026-06-16

[37] Pandit, D.N., Ghosh, T.K.: Oxygen uptake in relation to group size in the juveniles of a climbing perch, Anabas testudineus (Bloch). Journal of Environmental Biology

[38] Mishra, A.P., Singh, B.R.: Oxygen uptake through water during early life of Anabas testudineus (Bloch). Hydrobiologia **66**(2), 129–133 (1979) https://doi.org/10.1007/BF00032041

[39] Natarajan, G.M.: Observations on the oxygen consumption in Indian air-breathing fishes. I. Oxygen consumption in the climbing perch, Anabas scandens (Cuvier). Comparative Physiology and Ecology **3**(4), 246–248 (1978)

[40] Panigrahi, K., Panigrahi, A.K., Misra, B.N.: Relationship of body length, body weight and oxygen uptake of Anabas scandens (Cuv. and Val.) during aging. Journal of Environmental Biology **5**(1), 9–13 (1984)

[41] Wilson, E.O.: The Insect Societies., (1971)

[42] Niven, J.E., Scharlemann, J.P.: Do insect metabolic rates at rest and during flight scale with body mass? Biology letters **1**(3), 346 (2005)

[43] Górecki, A.: Metabolic rate and energy budget in the bank vole. Acta Theriologica **13**, 341–365 (1968) https://doi.org/10.4098/AT.arch.68-20 . Accessed 2026-06-16

[44] Moura, M.R., Ceron, K., Guedes, J.J.M., *et al.*: Tetrapodtraits database. PLOS Biology **22**(7), 3002658 (2024) https://doi.org/10.1371/journal.pbio.3002658

[45] Fedyk, A.: Social thermoregulation in apodemus flavicollis (melchior, 1834). Acta Theriologica **16**(16), 221–229 (1971)

[46] Takeda, N.: The aggregation phenomenon in terrestrial isopods. In: Symposia of the Zoological Society of London, pp. 381–404 (1984)

[47] Wang, S., Zhu, Z., Yang, L., Li, H., Ge, B.: Body size and weight of pill bugs (armadillidium vulgare) vary between urban green space habitats. Animals **13**(5), 857 (2023)

[48] Nakaya, F., Saito, Y., Motokawa, T.: Switching of metabolic–rate scaling between allometry and isometry in colonial ascidians. Proceedings of the Royal Society of London. Series B: Biological Sciences **270**(1520), 1105–1113 (2003) https://doi.org/10.1098/rspb.2003.2347 . Accessed 2026-06-16

[49] Nakaya, F., Saito, Y., Motokawa, T.: Switching of metabolic-rate scaling between allometry and isometry in colonial ascidians. Proceedings of the Royal Society B: Biological Sciences **270**(1520), 1105 (2003)

[50] Chown, S.L., Marais, E., Terblanche, J.S., Klok, C.J., Lighton, J.R.B., Blackburn, T.M.: Scaling of insect metabolic rate is inconsistent with the nutrient supply network model. Functional Ecology **21**(2), 282–290 (2007) https://doi.org/10.1111/j.1365-2435.2007.01245.x . Accessed 2026-06-16

[51] Lighton, J.R.B.: Individual and Whole-Colony Respiration in an African Formicine Ant. Functional Ecology **3**(5), 523 (1989) https://doi.org/10.2307/2389566 . Accessed 2026-06-16

[52] Fonck, C.: On the energetic cost of sociality. Physiology & Behavior **59**(4-5), 713–719 (1996) https://doi.org/10.1016/0031-9384(95)02028-4 . Accessed 2026-06-16

[53] Peck, L.S., Barnes, D.K.A.: Metabolic flexibility: the key to long-term evolutionary success in Bryozoa? Proceedings of the Royal Society of London. Series B: Biological Sciences **271**(suppl_3) (2004) https://doi.org/10.1098/rsbl.2003.0053 . Accessed 2026-06-16

[54] Shlaifer, A.: Studies in mass physiology: effect of numbers upon the oxygen consumption and locomotor activity of carassius auratus. Physiological Zoology **11**(4), 408–424 (1938)

[55] Fry, F.E.J., Hart, J.S.: The relation of temperature to oxygen consumption in the goldfish. The Biological Bulletin **94**(1), 66–77 (1948) https://doi.org/10.2307/1538211

[56] Ghosh, T., Pandit, D.: Association effect on the oxygen uptake in the juveniles of an air breathing fish channa puncata (bloch). j. Freshwater Biol **4**(3), 221–226 (1992)

[57] Singh, R., Prasad, M., Mishra, A., Singh, B.: Oxygen uptake through water during early life in channa punctatus (bloch)(pisces; ophicephaliformes). Hydrobiologia **87**(3), 211–215 (1982)

[58] Paffenhöfer, G.-A.: Nahrungsaufnahme, stoffumsatz und energiehaushalt des marinen hydroidpolypen clava multicornis. Helgoländer Wissenschaftliche Meeresuntersuchungen **18**(1), 1–44 (1968)

[59] Gebczyński, M.: Social regulation of body temperature in the bank vole. Acta Theriologica **14**(29), 427–440 (1969)

[60] McKechnie, A.E., Lovegrove, B.G.: Thermoregulation and the Energetic Significance of Clustering Behavior in the White-Backed Mousebird ( *Colius colius* ). Physiological and Biochemical Zoology **74**(2), 238–249 (2001) https://doi.org/10.1086/319669 . Accessed 2026-06-16

[61] Brown, C.R., Foster, G.G.: The thermal and energetic significance of clustering in the speckled mousebird, Colius striatus. Journal of Comparative Physiology B **162**(7), 658–664 (1992) https://doi.org/10.1007/BF00296648 . Accessed 2026-06-16

[62] Hartikainen, H., Humphries, S., Okamura, B.: Form and metabolic scaling in colonial animals. Journal of Experimental Biology, 093484 (2013) https://doi.org/10.1242/jeb.093484 . Accessed 2026-06-16

[63] Kotze, J., Bennett, N.C., Scantlebury, M.: The energetics of huddling in two species of mole-rat (Rodentia: Bathyergidae). Physiology & Behavior **93**(1-2), 215–221 (2008) https://doi.org/10.1016/j.physbeh.2007.08.016 . Accessed 2026-06-16

[64] Bennett, N.C., Jarvis, J.U.: Cryptomys damarensis. Mammalian species **2004**(756), 1–5 (2004)

[65] DeLong, J.P., Hanley, T.C., Vasseur, D.A.: Competition and the density dependence of metabolic rates. Journal of Animal Ecology **83**(1), 51–58 (2014) https:

//doi.org/10.1111/1365-2656.12065 . Accessed 2026-06-16

[66] Hébert, M.-P., Beisner, B.E., Maranger, R.: A compilation of quantitative functional traits for marine and freshwater crustacean zooplankton. Ecology (2016)

[67] Yashchenko, V., Fossen, E.I., Kielland, N., Einum, S.: Negative relationships between population density and metabolic rates are not general. Journal of Animal Ecology **85**(4), 1070–1077 (2016) https://doi.org/10.1111/1365-2656.12515 . Accessed 2026-06-16

[68] Fabricius, K., Klumpp, D.: Widespread mixotrophy in reef-inhabiting soft corals:the influence of depth, and colony expansion and contraction on photosynthesis. Marine Ecology Progress Series **125**, 195–204 (1995) https://doi.org/10.3354/meps125195 . Accessed 2026-06-16

[69] Olson, R.: In situ measurement of photosynthesis and respiration in the ascidian-prochloron symbiosis didemnum molle. In: Proceedings of the 5th International Coral Reef Congress, vol. 5, pp. 257–262 (1985)

[70] Acuña, J., Lopez-Urrutia, A., Colin, S.: Data compilation of marine pelagic organism oxygen respiration rates and biomasses. Pangaea (2014)

[71] Hughes, D.J., Hughes, R.N.: Metabolic implications of modularity: studies on the respiration and growth of *Electra pilosa*. Philosophical Transactions of the Royal Society of London. B, Biological Sciences **313**(1159), 23–29 (1986) https://doi.org/10.1098/rstb.1986.0023 . Accessed 2026-06-16

[72] Paterson, C.G.: Effect of Aggregation on the Respiration Rate of the Freshwater Unionid Bivalve, Elliptio complanata (Solander). Freshwater Invertebrate Biology **2**(3), 139–146 (1983) https://doi.org/10.2307/1467088 . Accessed 2026-06-16

[73] Tojo, S., Nagase, Y., Filippi, L.: Reduction of respiration rates by forming aggregations in diapausing adults of the shield bug, Parastrachia japonensis. Journal of Insect Physiology **51**(10), 1075–1082 (2005) https://doi.org/10.1016/j.jinsphys.2005.05.006 . Accessed 2026-06-16

[74] Schoombie, R.E., Boardman, L., Groenewald, B., Glazier, D.S., Van Daalen, C.E., Clusella-Trullas, S., Terblanche, J.S.: High metabolic and water-loss rates in caterpillar aggregations: evidence against the resource-conservation hypothesis. Journal of Experimental Biology, 095554 (2013) https://doi.org/10.1242/jeb.095554 . Accessed 2026-06-16

[75] Gallé, L.: RESPIRATION AS ONE OF THE MANIFESTATIONS OF THE GROUP EFFECT IN ANTS

[76] Schultheiss, P., Nooten, S.S., Wang, R., Wong, M.K., Brassard, F., Guénard, B.: The abundance, biomass, and distribution of ants on earth. Proceedings of the National Academy of Sciences **119**(40), 2201550119 (2022)

[77] Geevarghese, C., John, P.A.: Effect of certain environmental and intrinsic factors on the oxygen uptake of a benthic gobiid fish, *Glossogobius giuris* (ham.). Geobios **11**, 3–7 (1984)

[78] Withers, P.C., Jarvis, J.U.M.: The effect of huddling on thermoregulation and oxygen consumption for the naked mole-rat. Comparative Biochemistry and Physiology Part A: Physiology **66**(2), 215–219 (1980) https://doi.org/10.1016/0300-9629(80)90154-1 . Accessed 2026-06-16

[79] Yahav, S., Buffenstein, R.: Huddling Behavior Facilitates Homeothermy in the Naked Mole Rat *Heterocephalus glaber*. Physiological Zoology **64**(3), 871–884 (1991) https://doi.org/10.1086/physzool.64.3.30158212 . Accessed 2026-06-16

[80] White, C.R., Kearney, M.R., Matthews, P.G.D., Kooijman, S.A.L.M., Marshall, D.J.: A Manipulative Test of Competing Theories for Metabolic Scaling. The American Naturalist **178**(6), 746–754 (2011) https://doi.org/10.1086/662666 . Accessed 2026-06-16

[81] Stoltz, J.A., Andrade, M.C.B., Kasumovic, M.M.: Developmental plasticity in metabolic rates reinforces morphological plasticity in response to social cues of sexual selection. Journal of Insect Physiology **58**(7), 985–990 (2012) https://doi.org/10.1016/j.jinsphys.2012.05.002 . Accessed 2026-06-16

[82] Baruffaldi, L., Andrade, M.C.: Does female control and male mating system predict courtship investment and mating outcomes? a comparative study in five widow spider species (genus latrodectus) tested under similar laboratory conditions. BMC Ecology and Evolution **24**(1), 86 (2024)

[83] Anderson, J.F.: Respiratory energetics of two Florida harvestmen. Comparative Biochemistry and Physiology Part A: Physiology **105**(1), 67–72 (1993) https://doi.org/10.1016/0300-9629(93)90174-3 . Accessed 2026-06-16

[84] Choi, Y., Shin, D., Hong, C.P., Shin, D.-M., Cho, S.-H., Kim, S.S., Bae, M.A., Hong, S.H., Jang, M., Cho, Y., *et al.*: The effects of environmental microplastic on wharf roach (ligia exotica): A multi-omics approach. Chemosphere **335**, 139122 (2023)

[85] Canals, M., Rosenmann, M., Bozinovic, F.: Energetics and geometry of huddling in small mammals. Journal of Theoretical Biology **141**(2), 181–189 (1989) https://doi.org/10.1016/S0022-5193(89)80016-5 . Accessed 2026-06-16

[86] Ashwell, K.: Encephalization of australian and new guinean marsupials. Brain, Behavior and Evolution **71**(3), 181–199 (2008)

[87] McManus, J., Singer, C.: Social thermoregulation in the mongolian gerbil, meriones unguiculatus. Bulletin New Jersey Academy of Science **20**, 20–25 (1975)

[88] Shick, J.M., Hoffmann, R.J., Lamb, A.N.: Asexual Reproduction, Population Structure, and Genotype-Environment Interactions in Sea Anemones. American Zoologist **19**(3), 699–713 (1979) https://doi.org/10.1093/icb/19.3.699 . Accessed 2026-06-16

[89] Walsh, P.J., Somero, G.N.: Temperature adaptation in sea anemones: Physiological and biochemical variability in geographically separate populations of Metridium senile. Marine Biology **62**(1), 25–34 (1981) https://doi.org/10.1007/BF00396948 . Accessed 2026-06-16

[90] Trojan, P., Wojciechowska, B.: The effect of huddling on the resting metabolism rate of the european common vole microtus arvalis (pall). Bulletin de L’academie Polonaise des sciences. Serie des Sciences Biologiques **16**(2), 107–109 (1968)

[91] Gebczyńska, Z.: Bioenergetics of a root vole population. Acta Theriologica **15**(3), 33–66 (1970)

[92] Andrews, R.V., Phillips, D., Makihara, D.: Metabolic and thermoregulatory consequences of social behaviors between Microtus townsendii. Comparative Biochemistry and Physiology Part A: Physiology **87**(2), 345–348 (1987) https://doi.org/10.1016/0300-9629(87)90133-2 . Accessed 2026-06-16

[93] Donnelly, H.T.: Oxygen consumption, activity and body fat in normal and hairless mice. Laboratory Animals **16**(2), 167–171 (1982) https://doi.org/10.1258/002367782781110016 . Accessed 2026-06-16

[94] Stanier, M.W.: Effect of body weight, ambient temperature and huddling on oxygen consumption and body temperature of young mice. Comparative Biochemistry and Physiology Part A: Physiology **51**(1), 79–82 (1975) https://doi.org/10.1016/0300-9629(75)90416-8 . Accessed 2026-06-16

[95] Myrcha, A.: Bioenergetics of an experimental population and individual laboratory mice. Acta Theriologica **20**, 175–226 (1975) https://doi.org/10.4098/AT.arch.75-17 . Accessed 2026-06-16

[96] Muradian, R., Issa, S., Jaffe, K.: Energy consumption of termite colonies of nasutitermes ephratae (isoptera: Termitidae). Physiology & behavior **66**(5), 731–735 (1999)

[97] Hou, C., Kaspari, M., Vander Zanden, H.B., Gillooly, J.F.: Energetic basis of colonial living in social insects. Proceedings of the National Academy of Sciences **107**(8), 3634–3638 (2010) https://doi.org/10.1073/pnas.0908071107 . Accessed 2026-06-16

[98] Seid, M.A., Castillo, A., Wcislo, W.T.: The allometry of brain miniaturization in ants. Brain Behavior and Evolution **77**(1), 5–13 (2011)

[99] Laursen, D.C., Silva, P.I.M., Larsen, B.K., Höglund, E.: High oxygen consumption rates and scale loss indicate elevated aggressive behaviour at low rearing density, while elevated brain serotonergic activity suggests chronic stress at high rearing densities in farmed rainbow trout. Physiology & Behavior **122**, 147–154 (2013) https://doi.org/10.1016/j.physbeh.2013.08.026 . Accessed 2026-06-16

[100] FishBase. World Wide Web electronic publication. version (06/2026) (2026). https://fishbase.org

[101] Ritz, D.A.: Is social aggregation in aquatic crustaceans a strategy to conserve energy? **57** (2000)

[102] Ritz, D.A., Foster, E.G., Swadling, K.M.: Benefits of swarming: mysids in larger swarms save energy. Journal of the Marine Biological Association of the United Kingdom **81**(3), 543–544 (2001) https://doi.org/10.1017/S0025315401004210 . Accessed 2026-06-16

[103] Putaala, A., Hohtola, E., Hissa, R.: The effect of group size on metabolism in huddling grey partridge (Perdix perdix). Comparative Biochemistry and Physiology Part B: Biochemistry and Molecular Biology **111**(2), 243–247 (1995) https://doi.org/10.1016/0305-0491(94)00246-Q . Accessed 2026-06-16

[104] Shik, J.Z.: The metabolic costs of building ant colonies from variably sized subunits. Behavioral Ecology and Sociobiology **64**(12), 1981–1990 (2010) https://doi.org/10.1007/s00265-010-1009-x . Accessed 2026-06-16

[105] Jokiel, P., Morrissey, J.: Influence of size on primary production in the reef coral pocillopora damicornis and the macroalga acanthophora spicifera. Marine Biology **91**(1), 15–26 (1986)

[106] Waters, J., Holbrook, C., Fewell, J., Harrison, J.: Allometric Scaling of Metabolism, Growth, and Activity in Whole Colonies of the Seed-Harvester Ant *Pogonomyrmex californicus*. The American Naturalist **176**(4), 501–510 (2010) https://doi.org/10.1086/656266 . Accessed 2026-06-16

[107] Scantlebury, M., Bennett, N.C., Speakman, J.R., Pillay, N., Schradin, C.: Huddling in groups leads to daily energy savings in free-living African Four-Striped Grass Mice, *Rhabdomys pumilio*. Functional Ecology **20**(1), 166–173 (2006) https://doi.org/10.1111/j.1365-2435.2006.01074.x . Accessed 2026-06-16

[108] Jørgensen, E.H., Christiansen, J.S., Jobling, M.: Effects of stocking density on food intake, growth performance and oxygen consumption in Arctic charr (Salvelinus alpinus). Aquaculture **110**(2), 191–204 (1993) https://doi.org/10.1016/0044-8486(93)90272-Z . Accessed 2026-06-16

[109] Vollmer, S., Edmunds, P.: Allometric scaling in small colonies of the scleractinian coral Siderastrea siderea (Ellis and Solander). The Biological Bulletin **199**(1), 21–28 (2000) https://doi.org/10.2307/1542703 . Accessed 2026-06-16

[110] Hoshi, T.: Studies on physiology and ecology of plankton xii. changes in o2-consumption of the daphnid, simocephalus vetulus, with the decrease of o2-concentration. The Science Reports of the Tohoku University, Fourth Series, Biology **23**, 27 (1957)

[111] Tomlinson, S., Withers, P.C., Maloney, S.K.: Huddling behaviour and energetics of Sminthopsis spp. (Marsupialia, Dasyruidae) in response to environmental challenge. Physiology & Behavior **128**, 9–15 (2014) https://doi.org/10.1016/j.physbeh.2014.01.020 . Accessed 2026-06-16

[112] Vanthournout, B., Greve, M., Bruun, A., Bechsgaard, J., Overgaard, J., Bilde, T.: Benefits of Group Living Include Increased Feeding Efficiency and Lower Mass Loss during Desiccation in the Social and Inbreeding Spider Stegodyphus dumicola. Frontiers in Physiology **7** (2016) https://doi.org/10.3389/fphys.2016.00018 . Accessed 2026-06-16

[113] Tanaka, S., Wolda, H., Denlinger, D.L.: Group size affects the metabolic rate of a tropical beetle. Physiological Entomology **13**(2), 239–241 (1988)

[114] Brenner, F.J.: METABOLISM AND SURVIVAL TIME OF GROUPED STARLINGS AT VARIOUS TEMPERATURES. THE WILSON BULLETIN

[115] Smatresk, N.J., Herreid, C.F.: Group Metabolism in Swordtails, Xiphophorus helleri, under Controlled Oxygen Conditions. Copeia **1980**(3), 562 (1980) https://doi.org/10.2307/1444543 . Accessed 2026-06-16

[116] Larson, R.J.: Respiration and carbon turnover rates of medusae from the NE Pacific. Comparative Biochemistry and Physiology Part A: Physiology **87**(1), 93–100 (1987) https://doi.org/10.1016/0300-9629(87)90430-0 . Accessed 2026-06-16

[117] Fitt, W.K.: Photosynthesis, respiration, and contribution to community productivity of the symbiotic sea anemone anthopleura elegantissima (brandt, 1835). Journal of Experimental Marine Biology and Ecology **61**(3), 213–232 (1982)

[118] Shick, J.M., Brown, W.I., Dolliver, E.G., Kayar, S.R.: Oxygen Uptake in Sea Anemones: Effects of Expansion, Contraction, and Exposure to Air and the Limitations of Diffusion. Physiological Zoology **52**(1), 50–62 (1979) https://doi.org/10.1086/physzool.52.1.30159931 . Accessed 2026-12-04

[119] Hüppop, K.: Oxygen consumption of astyanax fasciatus (characidae, pisces): a comparison of epigean and hypogean populations. Environmental Biology of Fishes **17**(4), 299–308 (1986)

[120] Lighton, J.R.B., Bartholomew, G.A., Feener, D.H.: Energetics of Locomotion and Load Carriage and a Model of the Energy Cost of Foraging in the Leaf-Cutting Ant Atta colombica Guer. Physiological Zoology **60**(5), 524–537 (1987) https://doi.org/10.1086/physzool.60.5.30156127 . Accessed 2026-06-16

[121] Schneider, G.: Estimation of food demands of *Aurelia aurita* medusae populations in the Kiel Bight/Western Baltic. Ophelia **31**(1), 17–27 (1989) https://doi.org/10.1080/00785326.1989.10430848 . Accessed 2026-06-16

[122] Yakovleva, K.K.: Translation Series No.2218

[123] Thonney, M., Touchberry, R., Goodrich, R., Meiske, J.: Instraspecies relationship between fasting heat production and body weight: a reevaluation of w. 75. Journal of Animal Science **43**(3), 692–704 (1976)

[124] Head, K.R.: Respiration of the bivalved molluscs mytilus edulis l. and brachidontes demissus plicatulus lamarck as a function of size and temperature. Comparative Biochemistry and Physiology **7**(1-2), 89–101 (1962)

[125] Krüger, F.: Stoffwechsel und wachstum bei scyphomedusen. Helgoländer wissenschaftliche Meeresuntersuchungen **18**(4), 367–383 (1968)

[126] Ikeda, T., Mitchell, A.: Oxygen uptake, ammonia excretion and phosphate excretion by krill and other antarctic zooplankton in relation to their body size and chemical composition. Marine biology **71**(3), 283–298 (1982)

[127] Lighton, J.R.B., Bartholomew, G.A.: Standard energy metabolism of a desert harvester ant, *Pogonomyrmex rugosus* : Effects of temperature, body mass, group size, and humidity. Proceedings of the National Academy of Sciences **85**(13), 4765–4769 (1988) https://doi.org/10.1073/pnas.85.13.4765 . Accessed 2026-06-16

[128] Cetta, C.M., Madin, L.P., Kremer, P.: Respiration and excretion by oceanic salps. Marine Biology **91**(4), 529–537 (1986) https://doi.org/10.1007/BF00392605 . Accessed 2026-06-16

[129] Hughes, R.N.: Reproduction of scrobicularia plana da costa (pelecypoda: Semelidae) in north wales. Veliger **14**(1), 77–81 (1971)

[130] Vogt, J.T., Appel, A.G.: Standard metabolic rate of the fire ant, Solenopsis invicta Buren: effects of temperature, mass, and caste. Journal of Insect Physiology **45**(7), 655–666 (1999) https://doi.org/10.1016/S0022-1910(99)00036-0 . Accessed 2026-06-16

[131] Larson, R.J.: Costs of transport for the scyphomedusa *Stomolophus meleagris* L. Agassiz. Canadian Journal of Zoology **65**(11), 2690–2695 (1987) https://doi.org/10.1139/z87-408 . Accessed 2026-06-16

[132] Jiang, A.-l., Lin, J., Wang, C.-h.: Physiological energetics of the ascidian Styela clava in relation to body size and temperature. Comparative Biochemistry and Physiology Part A: Molecular & Integrative Physiology **149**(2), 129–136 (2008) https://doi.org/10.1016/j.cbpa.2006.08.047 . Accessed 2026-06-16

[133] Fisher, T.R.: OXYGEN UPTAKE OF THE SOLITARY TUNICATE *STYELA PLICATA*. The Biological Bulletin **151**(2), 297–305 (1976) https://doi.org/10.2307/1540662 . Accessed 2026-06-16
